# Rethinking inosine as an antioxidant: purine catabolism generates H₂O₂ and primes NRF2 signaling in human and murine fibroblasts

**DOI:** 10.64898/2026.12.18.775179

**Authors:** Chaimae Bahou, Pragya Nagar, Noelle Rychen, Mustafa Besic, Marine Mausy, Fiona C Burkhard, Pamela Nicholson, Alexander A Bigger-Allen, Raphael Röthlisberger, Rosalyn M Adam, Beat Roth, Katia Monastyrskaya, Ali Hashemi Gheinani

## Abstract

Inosine, a purine nucleoside with reported neuroprotective, anti-inflammatory and antioxidant activity, has been proposed to protect against oxidative DNA damage. However, its catabolism via purine nucleoside phosphorylase (PNP) and xanthine oxidase (XO) generates reactive oxygen species, so its net effect on genome integrity may be context dependent. We tested whether inosine modifies hydrogen peroxide (H₂O₂)-induced DNA damage in human (CCD1) and murine fibroblasts, using comet assays with multivariate analysis. Inosine was applied as a 24 h pretreatment, post-exposure treatment or both across a repair time course,; the PARP inhibitor olaparib, in wild-type and Parp1-deficient cells, benchmarked assay sensitivity. Across conditions, inosine (100 µM–1 mM) neither reduced H₂O₂-induced damage nor accelerated its resolution, and left apoptosis and cell-cycle distribution unchanged. In contrast, olaparib delayed repair and suppressed PARylation in a PARP1-dependent manner. Inosine increased cellular H₂O₂; this was abolished by the PNP inhibitor 8-aminoguanine (8-AG) but only marginally reduced by the XO inhibitor allopurinol, placing the source at or downstream of PNP. Metabolomics confirmed PNP inhibition by 8-AG in intact cells, where hypoxanthine depleted, while inosine accumulated. Inosine induced an NRF2-dependent antioxidant program, confirmed by an antioxidant response element–luciferase reporter assay, without altering DNA repair gene expression. Inosine is therefore metabolically active but not genoprotective: rather than scavenging oxidants, it imposes a low-level, PARP1-independent oxidative burden consistent with a hormetic-type conditioning stimulus. Flux through the PNP/XO axis may determine whether inosine is net protective or pro-oxidant, potentially explaining inconsistent genoprotection reported across studies.

**Highlights:**

- Inosine does not reduce H₂O₂-induced DNA damage in human or murine fibroblasts
- Olaparib delays resolution of oxidative DNA damage in a PARP1-dependent manner (WT vs Parp1-KO)
- Inosine raises cellular H₂O₂ through PNP-dependent purine catabolism; blocked by 8-AG but not by allopurinol
- Inosine induces an NRF2 program without engaging DNA repair-triggered transcription programme
- Inosine supplies a mild oxidative stimulus and primes antioxidant defenses

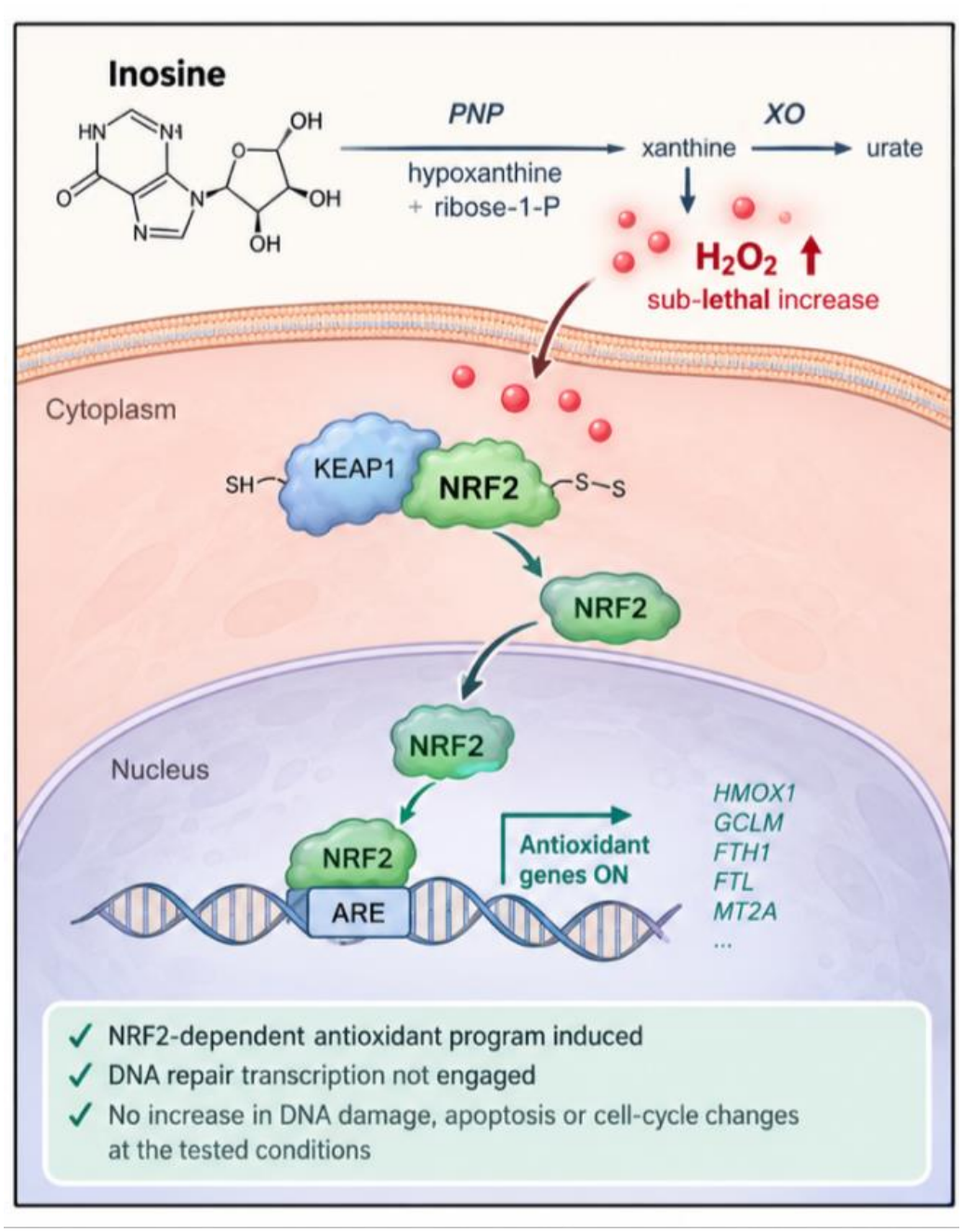

**Summary:** Inosine catabolism by purine nucleoside phosphorylase generates hydrogen peroxide and activates NRF2 signaling in fibroblasts, consistent with a mild hormetic stimulus that primes antioxidant defenses.

## 1. Introduction

Reactive oxygen species (ROS) are generated continuously during aerobic metabolism and rise sharply during ischemia–reperfusion, inflammation, and aging [1–9]. Hydrogen peroxide (H₂O₂) is widely used experimentally to induce oxidative stress and DNA damage, including oxidized bases such as 8-oxoguanine and DNA single-strand breaks (SSBs), largely through secondary formation of highly reactive oxidants [10, 11]. These lesions are repaired principally by base excision repair and the SSB repair pathway, in which poly(ADP-ribose) polymerase 1 (PARP1) serves as an early break sensor: PARP1 binds SSBs within seconds and marks lesion sites with poly(ADP-ribose) (PAR) synthesized from NAD⁺ to recruit downstream repair effectors [12, 13]. Persistent oxidative stress and DNA damage reinforce cellular dysfunction and genome instability, creating a cycle implicated in degenerative and age-associated disease [10]. Agents that dampen this loop; by lowering ROS, by supporting repair, or both; are therefore of substantial therapeutic interest.

Inosine, a purine nucleoside formed from adenosine by adenosine deaminase, has emerged as one such candidate. Across diverse models it has been reported to be neuroprotective and neurotrophic, promoting axonal remodeling and functional recovery after central nervous system injury [14–21], and anti-inflammatory and cytoprotective in colitis and septic shock [22, 23]. Its actions are mechanistically heterogeneous. Biochemically, inosine can serve as an alternative carbon source sustaining cellular metabolism under nutrient restriction [24]. Biologically, it signals through purinergic (adenosine) receptors; for example, attenuating neurogenic bladder overactivity via an A₂B-receptor/large-conductance potassium-channel axis [25, 26]. Its antioxidant and cytoprotective properties have been attributed in part to its catabolism to urate, a scavenger of reactive oxygen and nitrogen species [26–28]. Inosine is thus a metabolically and pharmacologically active nucleoside whose net effect is likely to depend on cell type, dose, and redox context.

Directly relevant to oxidative genome maintenance, we recently reported that inosine attenuates the oxidative DNA-damage response in the bladder after spinal cord injury (SCI) [29]. SCI induced markers of DNA damage (γH2AX, phosphorylated ATM substrates) and PARP activity (PAR) in bladder tissue, all reduced by systemic inosine; in vitro, rat bladder fibroblasts exposed to hydrogen peroxide (H₂O₂) showed increased DNA-damage signaling, both significantly diminished by inosine [29]. Those findings raised two questions that motivated the present study. First, is this genoprotection an inherent property of inosine, or is it specific to cell types, doses, and oxidative loads? Second, because comet assay-detected DNA damage reflects the balance between lesion formation and lesion removal, does inosine act by preventing damage or by accelerating its repair? PARP1, as the earliest responder to oxidative strand breaks and a proposed target of purine nucleosides, offered a tractable signaling pathway through which to distinguish these possibilities.

The redox behaviour of inosine is not unidirectional, because inosine itself is a substrate for ROS-generating metabolism, which complicates the issue. Purine nucleoside phosphorylase (PNP) converts inosine to hypoxanthine and ribose-1-phosphate, and hypoxanthine is then oxidized to xanthine and urate by xanthine oxidoreductase (XOR). XOR exists as a dehydrogenase (XDH) and an oxidase (XO) form, and only the latter transfers electrons to O₂ to generate superoxide and H₂O₂. Thus, although urate is an antioxidant, flux through the PNP–XOR axis can generate superoxide and H₂O₂ as byproducts [30]. H₂O₂ is the major oxidant produced by XO, accounting for approximately 75% of its ROS output under normoxic conditions [31]. The ribose-1-phosphate released by PNP also enters glycolysis and the pentose phosphate pathway and can sustain cellular metabolism [24], so PNP-dependent flux has a metabolic as well as a purine-oxidative arm. In the lower urinary tract this balance appears consequential: hypoxanthine accumulation has been linked to increasing oxidative tissue damage with age, and inhibiting PNP with the endogenous inhibitor 8-aminoguanine (8-AG) rescues redox and mitochondrial parameters in aged urothelium [32, 33]. Beyond their effects on redox balance, purines including inosine and, more potently, hypoxanthine can inhibit PARP1 under specific conditions [34]. Whether inosine is net protective or net pro-oxidant in a given system may therefore depend on the relative flux through PNP and XOR, the proportion of XOR in its oxidase form, and the cellular redox context.

This occurrence also raises a third possibility that is rarely considered for a putative antioxidant: that a compound generating low-level ROS may act less as a scavenger and more as a conditioning stimulus. Sub-lethal oxidative challenge induces adaptive, NRF2-dependent antioxidant programs that raise cellular stress tolerance without causing injury, a response conserved across mammals, C. elegans, and Drosophila [35, 36]. If inosine’s own catabolism supplies such a stimulus, its cellular consequences would be neither purely protective nor purely damaging. We therefore asked whether inosine genuinely protects DNA against oxidative damage and, if not, whether its own metabolism explains why. We tested whether inosine alters H₂O₂-induced DNA damage in human and murine fibroblasts, applying it before, after, or both before and after oxidative injury. To confirm that our approach could detect real changes in DNA repair, we benchmarked it against the PARP inhibitor olaparib [37]. We then asked whether inosine itself generates H₂O₂, whether this depends on the PNP/XOR pathway, and how inosine reshapes the cellular transcriptional response. Under the conditions tested, inosine does not protect fibroblasts from H₂O₂-induced DNA damage despite its reported cytoprotective properties; instead, it increases PNP-dependent H₂O₂ production, and activates an NRF2 antioxidant programme, identifying purine catabolism as a countervailing mechanism and reframing inosine as a source of mild oxidative stress with hormetic properties rather than a straightforward antioxidant.

## 2. Results

### 2.1 Multivariate comet-assay features discriminate oxidative DNA damage and reveal time-dependent repair

To establish that our comet-assay pipeline detects H₂O₂-induced DNA damage, we first characterised the extracted feature set in control versus H₂O₂-treated cells (Supplementary Fig. 1). Olive moment correlated strongly with the tail-based descriptors (tail moment, tail DNA %, tail length), supporting its use as a representative summary statistic. PCA separated control from H₂O₂-treated cells along PC1, which captured the large majority of variance (92.5%), and this separation was reproduced by UMAP and by a ranked panel of the most discriminative features, with damage-associated tail features increasing consistently with H₂O₂. These analyses confirm that the feature set reliably distinguishes damaged from undamaged cells, although this validation addresses detection of gross damage and does not by itself establish sensitivity to the smaller, treatment-level differences examined below. Having validated detection, we next defined the intrinsic repair kinetics of the cells (Supplementary Fig. 2). In the alkaline assay, Olive moment was maximal 15min after H₂O₂, remained elevated at 1 h, and declined substantially by 2 h toward control levels, with a comparable trajectory in the neutral assay and only modest differences in resolution kinetics between the two, consistent with both assays reporting oxidative DNA lesions. This time-dependent resolution over approximately 2 h provides the reference against which candidate modifiers were evaluated.

### 2.2 Inosine pretreatment does not protect against H₂O₂-induced DNA damage

We first tested inosine as a 24-h pretreatment prior to H₂O₂ exposure in human CCD1 fibroblasts (Fig. 1A). Representative comet images showed an expected increase in damage with H₂O₂ in both alkaline and neutral conditions (Fig. 1B), confirmed by Olive moment quantification (Fig. 1C, D). Inosine pretreatment (100 µM, 200 µM or 1 mM) did not reduce H₂O₂-induced damage at any dose. In the alkaline assay, 100 µM and 1 mM were indistinguishable from H₂O₂ alone, while 200 µM showed a small but significant increase (Fig. 1C). In the neutral assay, 100 µM and 200 µM inosine significantly increased Olive moment relative to H₂O₂, and 1 mM inosine was unchanged (Fig. 1D). UMAP analysis showed complete intermixing of H₂O₂ and inosine-pretreated cells with no dose-ordered structure (Fig. 1E, F). We note that the alkaline assay was already near saturation after H₂O₂, leaving little dynamic range: all H₂O₂ treated groups in Fig.1C cluster at approximately 1.8 log units with narrow interquartile ranges, so the small increase at 200 µM should not be interpreted as a dose effect, whereas the neutral assay resolved differences in DSBs not apparent under alkaline conditions. Together, these data provide no evidence that inosine acts as a protective agent. We therefore asked whether inosine might instead influence the resolution of DNA damage after it occurs.

**Fig. 1.**
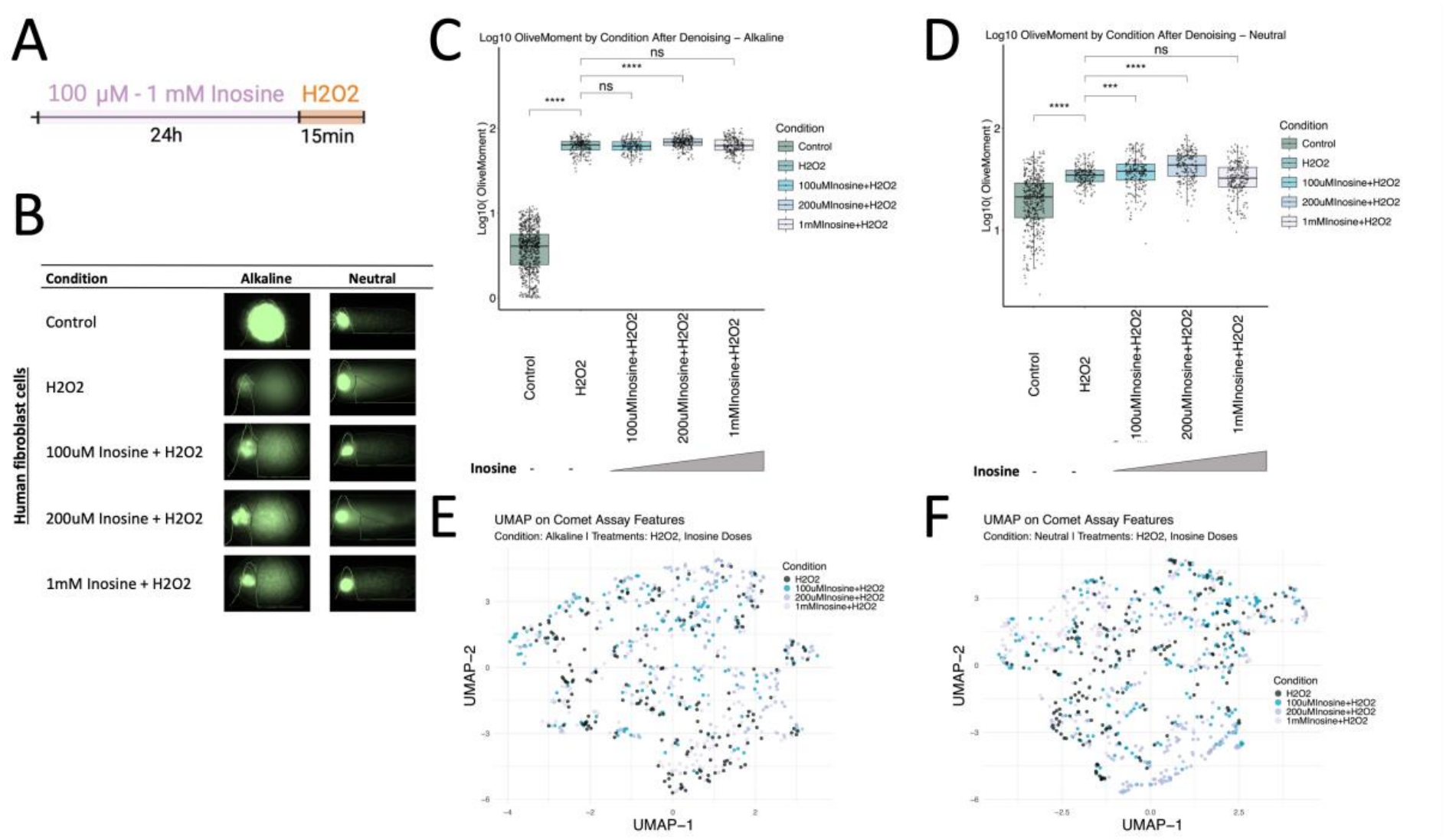
DNA damage resolution after oxidative stress is driven by intrinsic repair rather than inosine treatment. (A) Experimental design: CCD1 fibroblasts were serum-starved for 24 h and pretreated with increasing concentrations of inosine (100 μM, 200 μM, and 1 mM) for 24 h prior to exposure to H₂O₂ (250 µM, 15 min) to induce oxidative DNA damage. (B) Representative alkaline and neutral comet assay images showing DNA damage under indicated conditions: untreated control, H₂O₂ exposure, and inosine pretreatment followed by H₂O₂ challenge. Images are shown at the same scale. (C, D) Quantification of DNA damage by OpenComet analysis of Olive moment under alkaline (C) and neutral (D) comet conditions. Data are shown on a logarithmic scale, with significant comparisons indicated. (E, F) UMAP visualization of all comet assay features under alkaline (E) and neutral (F) conditions, comparing H₂O₂-treated cells with inosine pretreated cells (100 μM, 200 μM, and 1 mM).

### 2.3 Inosine exposure during the repair window modestly impairs DNA damage resolution

Since inosine pretreatment failed to prevent H₂O₂-induced damage, we next asked whether inosine applied *after* the insult could modulate repair kinetics. Fibroblasts were exposed to H₂O₂ (15 min) and then incubated with inosine (100 µM, 200 µM or 1 mM) for 30 min or 2 h (Fig. 2A–B). In the alkaline assay, at 30 min, 100 µM and 200 µM inosine were indistinguishable from H₂O₂ alone, while 1 mM showed a small significant increase. At 2 h, all three doses retained significantly higher Olive moment than H₂O₂ alone (p < 0.0001, p < 0.001, p < 0.0001), indicating a modest delay in resolution of alkaline-detectable strand damage (Fig. 2C). The neutral assay showed a comparable pattern, with inosine treated conditions significantly above H₂O₂ alone at both timepoints for most of the concentrations tested (Fig. 2D). UMAP analysis separated cells primarily by timepoint rather than by inosine dose, with treated and untreated cells intermixed within each recovery window (Fig. 2E–F).

**Fig. 2.**
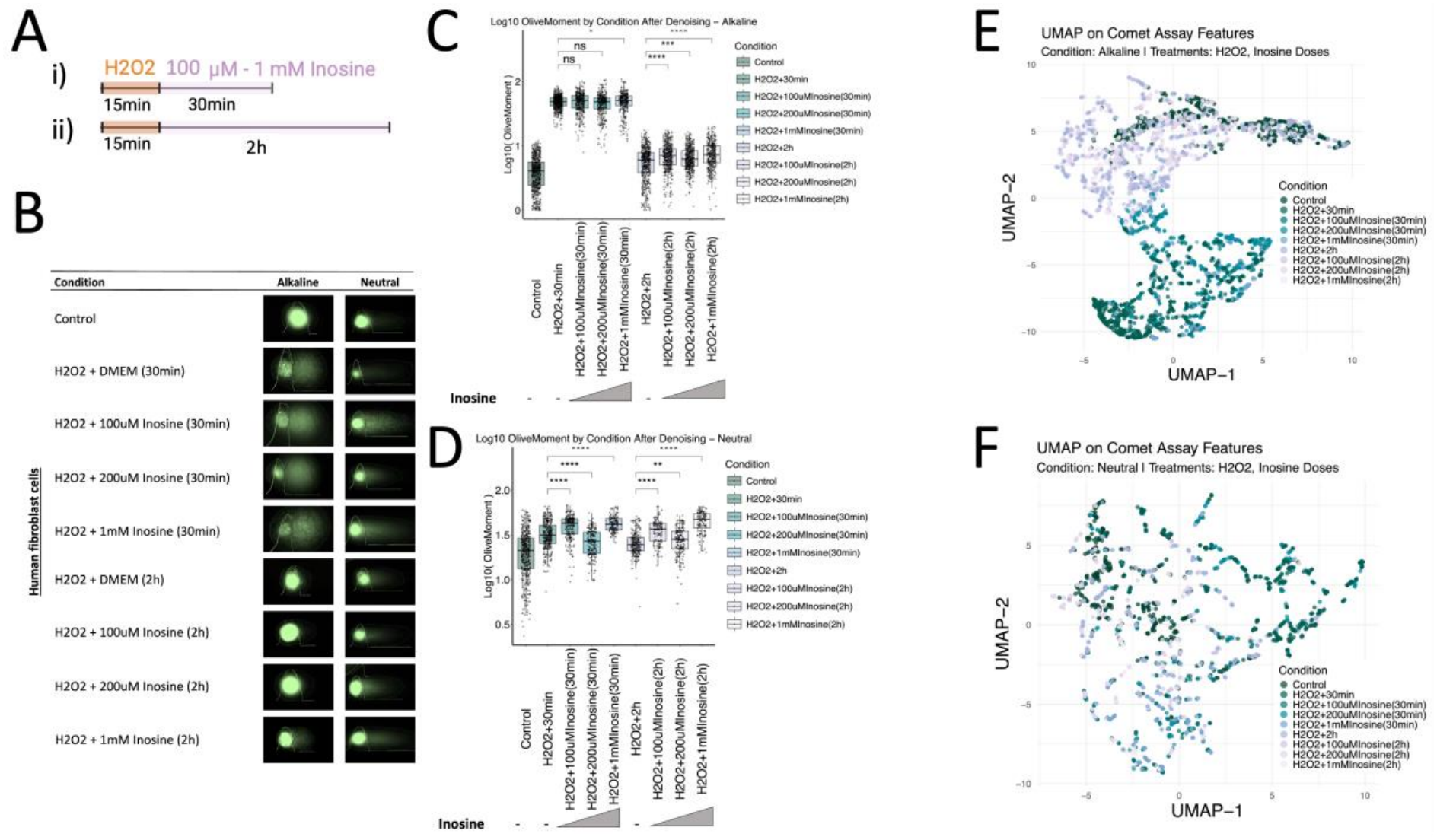
Inosine treatment does not override intrinsic DNA damage repair. (A) Experimental design: CCD1 fibroblasts were serum-starved for 24 h, exposed to H₂O₂ (250 µM, 15 min), and subsequently treated with increasing concentrations of inosine (100 μM, 200 μM, and 1 mM) for 30 min or 2 h before comet assay analysis. (B) Representative alkaline and neutral comet assay images showing DNA damage under indicated conditions: untreated control, H₂O₂ exposure followed by recovery in complete medium, and inosine post-treatment after H₂O₂ exposure. Images are shown at the same scale. (C, D) Quantification of DNA damage by OpenComet analysis of Olive moment under alkaline (C) and neutral (D) comet conditions. Data are shown on a logarithmic scale, with significant comparisons indicated. (E, F) UMAP visualization of all comet assay features under alkaline (E) and neutral (F) conditions, comparing control, H₂O₂-treated, and inosine post-treated cells (100 μM, 200 μM, and 1 mM).

Together, these results show that the large reduction in DNA damage during recovery reflects the intrinsic repair capacity of the cells and is not accelerated by inosine. Rather, its presence during the repair window is associated with a small but consistent residual excess of damage at 2 h, suggesting a mild inhibitory rather than protective role.

### 2.4 Olaparib-mediated repair inhibition is PARP1-dependent and confirms assay sensitivity to a bona fide repair block

With Parp1 being one of the first-line responders to oxidative strand break, we next asked whether the effect of inosine on repair could occur through modulation of Parp1. To address this, we first validated the pipeline against an established pharmacological Parp1 inhibitor. Olaparib is a clinically approved Parp1/2 inhibitor that acts not only by blocking catalytic PAR synthesis but also by trapping Parp1 on DNA, converting unrepaired single-strand breaks into cytotoxic protein-DNA adducts [37]; this trapping activity means that olaparib can generate strand breaks on its own, independently of an exogenous oxidative insult. Human CCD1 fibroblasts were exposed to H₂O₂ (15 min) followed by olaparib during a 24 h recovery (Fig. 3A–B). We focused on the alkaline assay here because PARP1 acts principally in single-strand break repair and base excision repair, lesions detected under alkaline but not neutral conditions.

**Fig. 3.**
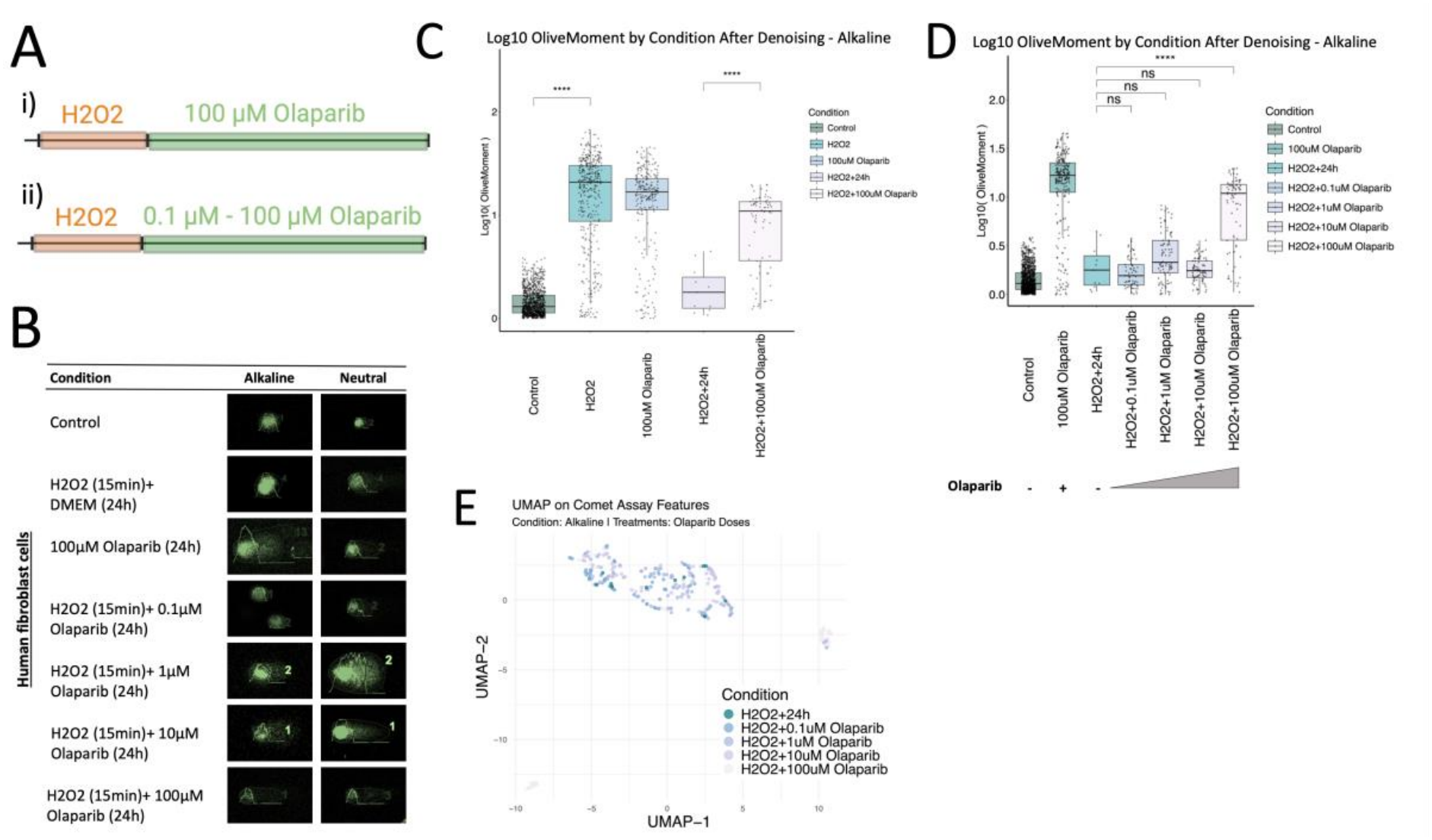
Intrinsic repair mechanisms are Parp1 mediated. (A) Experimental design: CCD1 fibroblasts were serum-starved for 24 h, exposed to H₂O₂ (250 µM, 15 min), and subsequently treated with olaparib (100 µM) or increasing olaparib (0.1–100 μM) for 24 h before comet assay analysis. (B) Representative alkaline and neutral comet assay images showing DNA damage under indicated conditions: untreated control, H₂O₂ exposure followed by 24 h recovery in complete medium, olaparib treatment, and olaparib post-treatment following H₂O₂ exposure. Images are shown at the same scale. (C, D) Quantification of DNA damage by OpenComet analysis of Olive moment under alkaline comet conditions. Data are shown on a logarithmic scale, with significant comparisons indicated. (E) UMAP visualization of all comet assay features under alkaline conditions, comparing H₂O₂-treated cells with 24 h recovery in increasing olaparib post-treated cells.

Olaparib (100 µM) yielded significantly more alkaline comet signal than medium alone (p < 0.0001; Fig. 3C), and olaparib alone also increased Olive moment relative to untreated control, consistent with PARP trapping which generated strand breaks independently of an oxidative insult. This panel must therefore be interpreted with caution: olaparib alone (24 h, median = 1.25 log units) produced a higher comet signal than H₂O₂ followed by 100 µM olaparib (median =1.0), so the elevated signal in the combination arm cannot be attributed unambiguously to failed repair of H₂O₂-induced lesions rather than to the genotoxicity of olaparib alone. Across the dose range (0.1–100 µM; Fig. 3D), signal above the recovery control was detectable only at 100 µM, with 0.1 and 1 µM indistinguishable from recovery alone. UMAP analysis mirrored this threshold behaviour, with the 100 µM condition forming a discrete cluster (Fig. 3E). Because an effect was seen only at a concentration an order of magnitude above clinical exposure [38], the on-target interpretation rests on the genetic comparison that follows rather than on dose-dependence.

To confirm that the olaparib effect on DNA repair occurs primarily through PARP1 inhibition, we compared olaparib treatment in wild-type and Parp1-KO mouse fibroblasts (Fig. 4A). In wild-type cells, H₂O₂-induced damage resolved toward control levels by 2 h, whereas olaparib applied during recovery (1 h and 2 h) sustained significantly elevated Olive moment relative to recovery alone (p < 0.0001; Fig. 4B). Parp1-KO cells showed a markedly different profile. Baseline damage after H₂O₂ was substantially higher than in wild-type and, critically, did not resolve over the 2 h recovery window, consistent with loss of PARP1-dependent single-strand break repair. Against this already-saturated background, olaparib produced no additional damage retention at 2 h (H₂O₂ + 2 h versus H₂O₂ + olaparib 2 h, ns, Fig. 4B). The time-course was consistent with this pattern: in wild-type cells the olaparib and vehicle-treated controls trajectories diverged significantly at 1 h and 2 h, whereas in Parp1-KO cells the two curves converged by 2 h (Fig. 4C); a residual divergence remained at 1 h in the knockout, consistent with the residual PAR signal detected in these cells (Supplementary Fig. 4B) and therefore with activity of PARP2 or other family members [39]. The comparison of the DNA damage pattern between wild-type and Parp1-knockout fibroblast indicates that olaparib induced retention of DNA damage is predominantly PARP1-dependent and on-target.

**Fig. 4.**
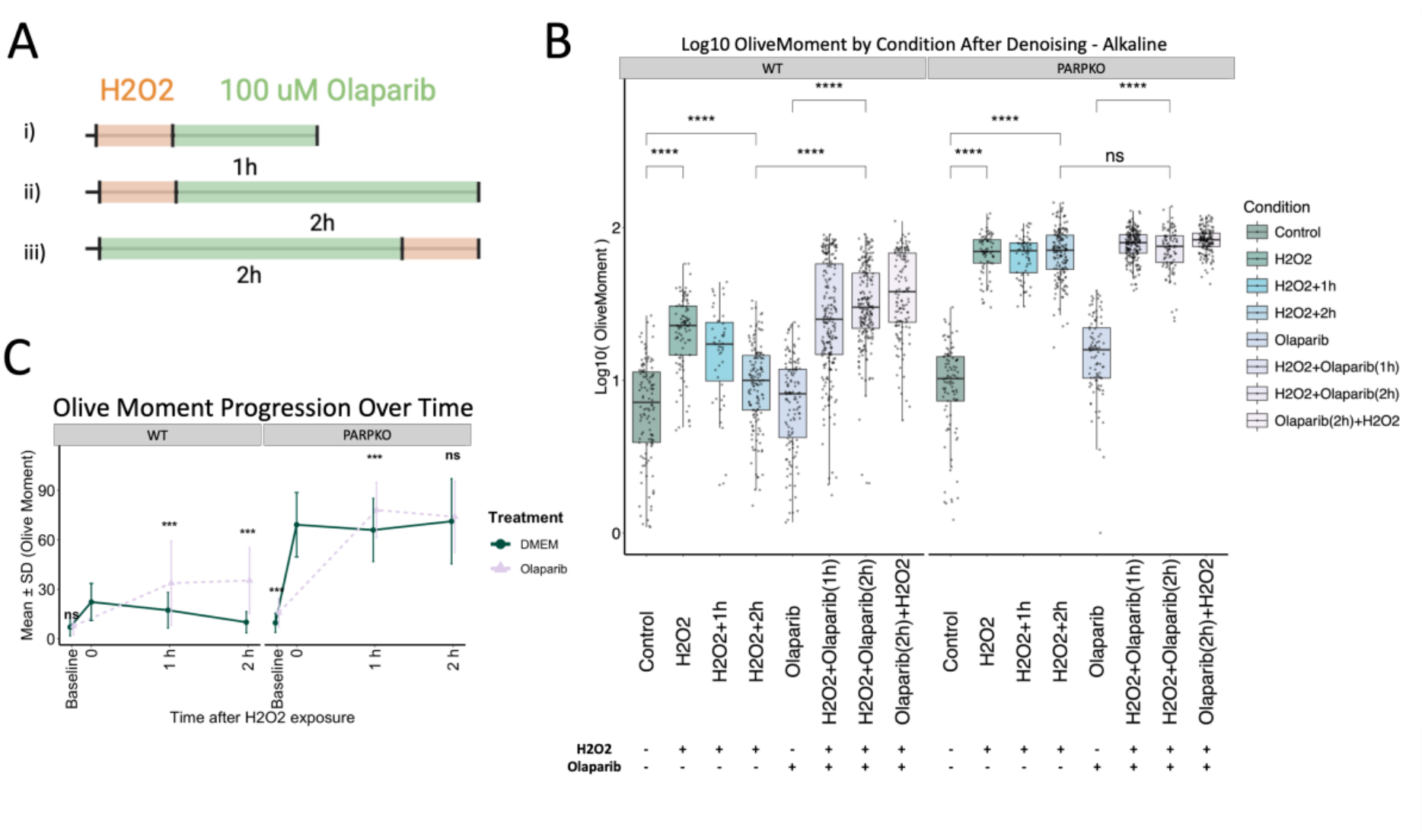
Temporal assessment of olaparib’s effect on DNA damage in mouse fibroblast cells (WT vs PARP KO) (A) Experimental design: WT and PARP KO mouse fibroblasts were serum-starved for 24 h and subjected to olaparib treatment (100 μM) either before or after H₂O₂-induced oxidative stress. Cells were exposed to H₂O₂ (250 µM, 15 min) followed by olaparib treatment for 1 or 2 h or pretreated with olaparib for 2 h prior to H₂O₂ exposure before comet assay analysis. (B) Quantification of DNA damage by OpenComet analysis of Olive moment (log scale) under alkaline comet conditions. Treatment groups include untreated control, H₂O₂ exposure, H₂O₂ recovery, olaparib alone, olaparib post-treatment after H₂O₂ exposure, and olaparib pretreatment before H₂O₂ challenge. Significant comparisons are indicated. (C) Time-dependent changes in Olive moment following H₂O₂ exposure under alkaline comet conditions. Mean ± SD values are shown at baseline and during recovery (0, 1 h, and 2 h) in control medium or olaparib-containing medium. Statistical significance is indicated by asterisks.

### 2.5 Inosine sustains H₂O₂-induced DNA damage in absence of *Parp1*

Having established that olaparib delays resolution of oxidative DNA damage in a PARP1-dependent manner, we next asked whether inosine, previously reported to act upstream of PARP1, could independently elevate DNA strand burden [29]. To investigate this, Parp1-KO fibroblasts were pre-treated with inosine for 24 h, exposed to H₂O₂ (15 min), and allowed to recover in presence of inosine or inosine + olaparib (*Fig. 5A*). Inosine alone significantly elevated Olive moment above untreated control (Fig. 6B; median = 0,85 versus = 0.45 log units in *Fig. 5C*), confirming that inosine generates strand damage in the absence of PARP1 (*Fig. 5C*). More strikingly, cells pre-treated with inosine and recovering in presence of inosine showed markedly higher damage than cells exposed to H₂O₂ alone at both 30 min and 2 h (p < 0.0001), despite the complete absence of PARP1 in this model (Supplementary Fig. 4A).The time-course showed that olive moment in vehicle-recovered cells declined progressively, consistent with active strand-break repair, whereas cells treated with inosine retained elevated DNA damage at 30 min and remained substantially above vehicle at 2 h (p < 0.001; Fig. *5*B), indicating that inosine sustains rather than resolves the initial DNA damage burden.

**Fig. 5.**
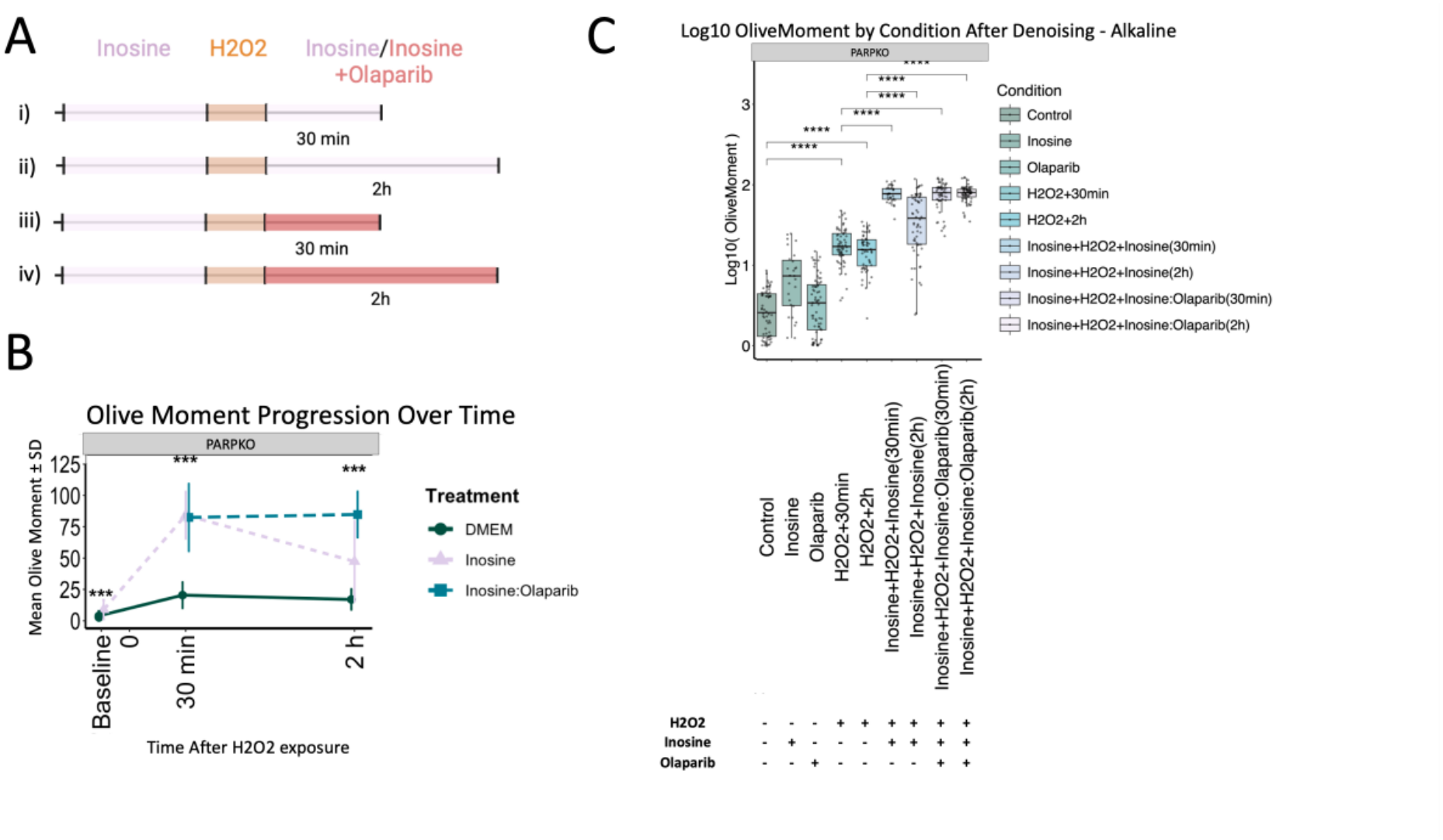
Effects of inosine and olaparib on oxidative DNA damage in PARP KO fibroblasts. (A) Experimental design: PARP KO mouse fibroblasts were serum-starved for 24 h and pretreated with inosine (1 mM) for 24 h. Following H₂O₂ exposure (250 µM, 15 min), cells were recovered in medium containing either inosine (1 mM) alone or inosine (1 mM) combined with olaparib (100 μM) for 30 min or 2 h before comet assay analysis. (B) Quantification of DNA damage by OpenComet analysis of Olive moment (log scale) under alkaline comet conditions. Treatment groups include untreated control, inosine alone, olaparib alone, H₂O₂ recovery, inosine pre- and post-treatment, and combined inosine/olaparib post-treatment. Significant comparisons are indicated. (C) Time-dependent changes in Olive moment following H₂O₂ exposure. Mean ± SD values are shown at baseline and during recovery (30 min and 2 h) in control medium, inosine-treated medium, or inosine plus olaparib-treated medium. Statistical significance is indicated by asterisks.

**Fig. 6.**
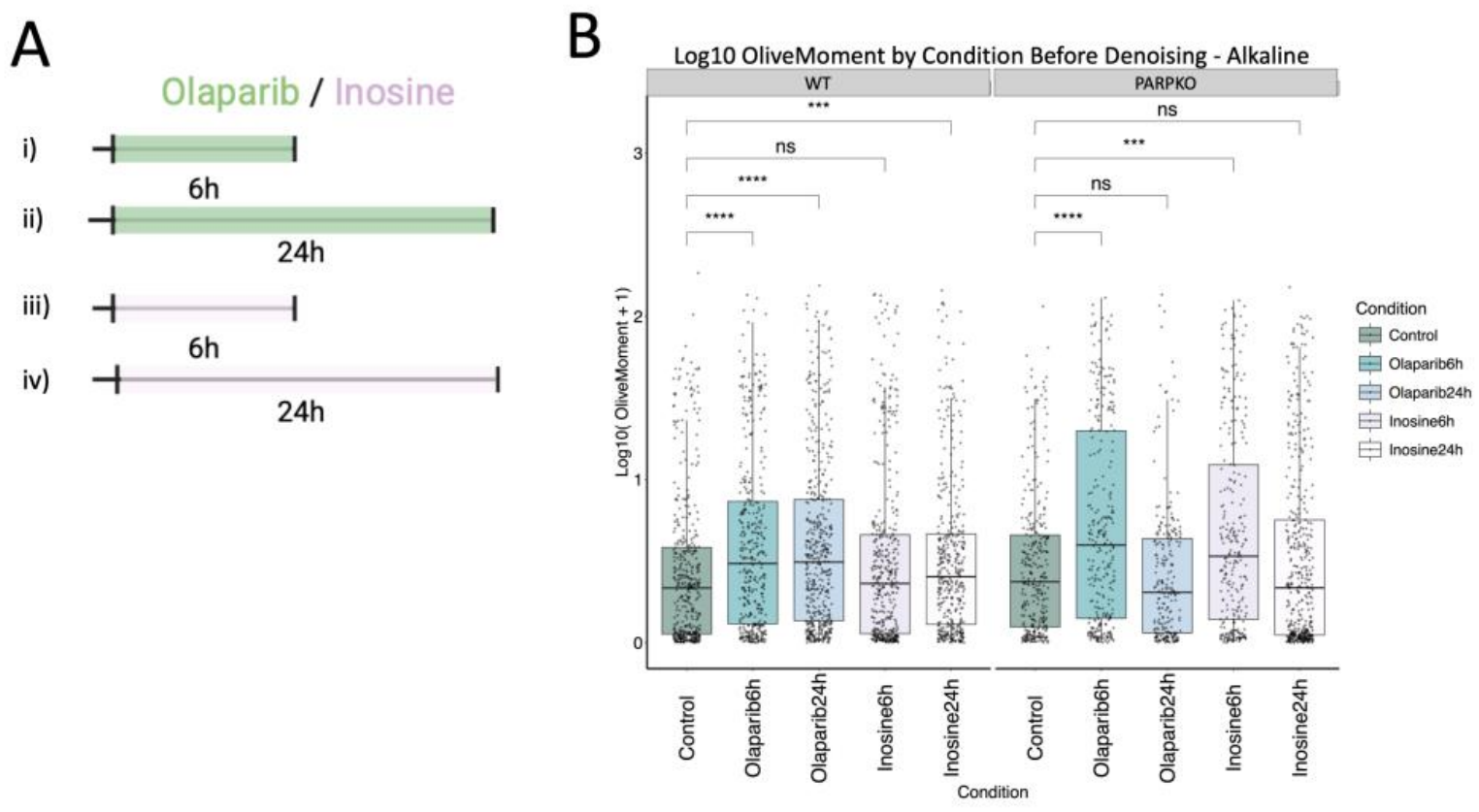
Effects of inosine and olaparib on oxidative DNA damage in PARP KO fibroblasts. (A) Experimental design: PARP KO mouse fibroblasts were serum-starved for 24 h and then treated with inosine (1 mM) or olaparib (100 μM) for 6 h or 24 h before comet assay analysis. (B) Quantification of DNA damage by OpenComet analysis of Olive moment (log scale) under alkaline comet conditions. Treatment groups include untreated control, inosine alone, olaparib alone for two timepoints 6 h and 24 h. Significant comparisons are indicated.

Adding olaparib to inosine during recovery further prevented the partial decline seen with inosine alone between 30 min and 2 h, keeping Olive moment at peak levels throughout (Fig. 5B, C). Since PARP1 is absent here, this residual olaparib effect cannot reflect canonical PARP1 inhibition and may indicate activity through PARP2 or other family members (Supplementary Fig. 4B; [39]).

The central finding is that inosine imposes a substantial and persistent DNA damage burden in cells lacking PARP1. This establishes that inosine-associated damage is PARP1-independent and does not operate through the pathway targeted by olaparib.

### 2.6 Inosine alone imposes a low-level strand burden without an oxidative challenge

Having observed elevated Olive moment in cells exposed to inosine alone (Fig. 5C), we next asked whether inosine generated strand damage at baseline, in the absence of an additional oxidative challenge. Wild-type and Parp1-KO fibroblasts were therefore treated with olaparib or inosine for 6 h or 24 h without H₂O₂ and analysed by alkaline comet assay (Fig. 6A). In wild-type cells, olaparib significantly elevated Olive moment relative to control at both timepoints (p < 0.0001), whereas inosine had no effect at 6 h and produced a smaller than olaparib, but significant increase at 24 h (p < 0.001; Fig. 6B). In Parp1-KO cells, both the inosine and the olaparib treatment produced a significant elevation of DNA damage at 6 h (p < 0.0001). The DNA damage in olaparib-treated Parp1-KO cells indicates that it has a direct DNA damaging effect in addition to being a PARP1/2 inhibitor. The higher extent and earlier appearance (6 h in Parp1-KO cells vs. 24 h in WT cells) of apparent inosine-mediated DNA damage in Parp1-KO cells might be attributed to the absence of counter-balancing PARP1 DNA repair We note that the effect sizes in this panel are small relative to the within-group spread, and that Fig. 6B is the only comet panel shown before denoising.

These findings indicate that inosine imposes a measurable DNA strand burden at baseline and that this burden is more apparent and detected earlier in the absence of PARP1.

### 2.7 Olaparib, but not inosine, suppresses H₂O₂-induced PARylation

We next assessed the biochemical correlate of these phenotypes by measuring PARylation by Western blot (Fig. 7A) and quantifying the signal across replicates (Fig. 7B). H₂O₂ (250 µM, 15 min) induced a robust increase in PAR that was strongly reduced by olaparib after 30 minutes, whereas inosine produced only a marginal and non-significant reduction relative to H₂O₂ + vehicle (Fig. 7A, B). At this time, neither compound induced detectable PAR in the absence of H₂O₂.

**Fig. 7.**
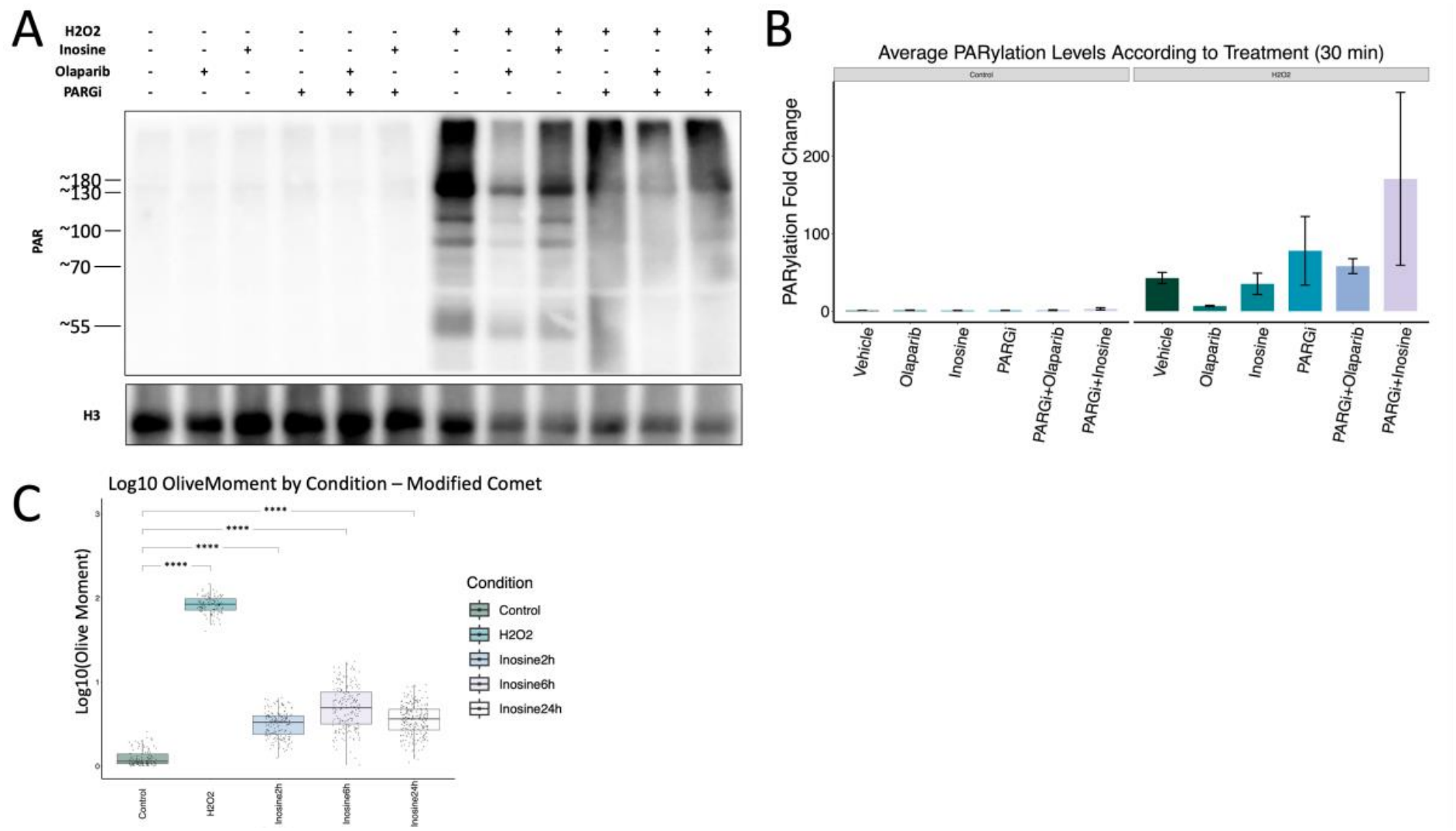
Inosine and olaparib Inhibit PARP1 activity. (A) Western blot analysis of PAR levels in CCD1 fibroblasts, either untreated or exposed to H₂O₂ (250 µM, 15 min) and recovered for 30 min in DMEM, inosine (1 mM), or olaparib (100 μM) in the absence of PARG inhibition. (B) Quantification of PAR signal normalized to total protein content (Amido Black staining). Data are representative of n =3 independent biological replicates. For quantification of the smear, the signal intensity was measured over the defined molecular-weight region of interest (150-80 kDa) using ImageJ. Background-subtracted integrated density was calculated for each lane and normalized to H3. (C) Quantification of DNA damage by OpenComet analysis of Olive moment (log scale) under modified comet conditions. Treatment groups include untreated control, H₂O₂ as a positive control, inosine alone for increasing timepoints: 2 h, 6 h and 24 h. Significant comparisons are indicated.

Since steady-state PAR reflects a balance between synthesis by PARP enzymes and removal by poly(ADP-ribose) glycohydrolase (PARG) [40], we used a PARG inhibitor (PARGi) to block degradation and isolate the synthesis component. PARGi titration showed dose-dependent PAR accumulation saturating at approximately 100 µM, and time-course blots confirmed that PARG inhibition traps otherwise transient PAR (Supplementary Fig. 5). With PARGi present, olaparib still reduced H₂O₂-induced PAR, whereas inosine did not; PARGi + inosine gave the highest PAR signal of any condition, exceeding PARGi alone (Fig. 7B), although the variance of this condition is large and the difference was not formally tested. This indicates that inosine does not inhibit PAR synthesis.

Additionally, to test whether the strand damage associated with inosine could result from nucleoside oxidation, we applied a modified comet assay incorporating Fpg and Nth to convert oxidized purines and pyrimidines into detectable strand breaks [41]. Inosine treatment significantly increased Olive moment relative to control at 2 h, 6 h and 24 h (all p < 0.0001), although the magnitude remained well below that produced by H₂O₂ (Fig. 7C). Together, these data separate the two compounds biochemically: olaparib acts as a genuine PARP inhibitor, suppressing PAR synthesis, whereas inosine leaves PARylation intact, yet generates a measurable DNA strand burden, consistent with a PARP1-independent mechanism, as suggested by the comet data.

### 2.8 Inosine-induced damage is insufficient to trigger apoptosis or cell-cycle arrest

Consistent with a modest scale of inosine-induced damage, baseline PARylation was not increased by inosine alone relative to vehicle, despite comet-assay evidence of low-level strand damage under the same conditions (Fig. 7A, B). This dissociation suggests the damage is below the threshold required to mount a robust PARP-dependent stress response. To exclude the possibility that a genuine inosine effect was masked by cytotoxicity, we assessed apoptosis (Annexin V/PI) and cell-cycle distribution (PI) 1 h after H₂O₂ ± inosine in human fibroblasts (Supplementary Fig. 6 A-D). Healthy-cell fractions remained high (∼90–93%) and apoptotic and necrotic fractions low (∼6-9%) across all conditions, with no significant differences between groups and broadly similar cell-cycle profiles; inosine post-treatment showed only a small, non-significant trend toward increased necrosis. These results indicate that the comet phenotypes reported above are not confounded by gross cell death, and that the DNA damage burden imposed by inosine alone is insufficient to trigger apoptosis, necrosis or cell-cycle arrest. We note that these viability data cover only the short recovery window; matched measurements at the 24 h olaparib and inosine timepoints would be needed to extend this interpretation.

### 2.9 Inosine elevates cellular H₂O₂ through PNP-dependent purine catabolism

Since inosine alone was sufficient to induce DNA damage without an H₂O₂ challenge, we hypothesised that this effect arises from reactive oxygen species (ROS) generated during inosine catabolism by purine nucleoside phosphorylase (PNP) and xanthine oxidase (XO) (Fig. 8A). We therefore asked whether inosine breakdown elevates cellular ROS in CCD1 fibroblasts.

**Fig. 8.**
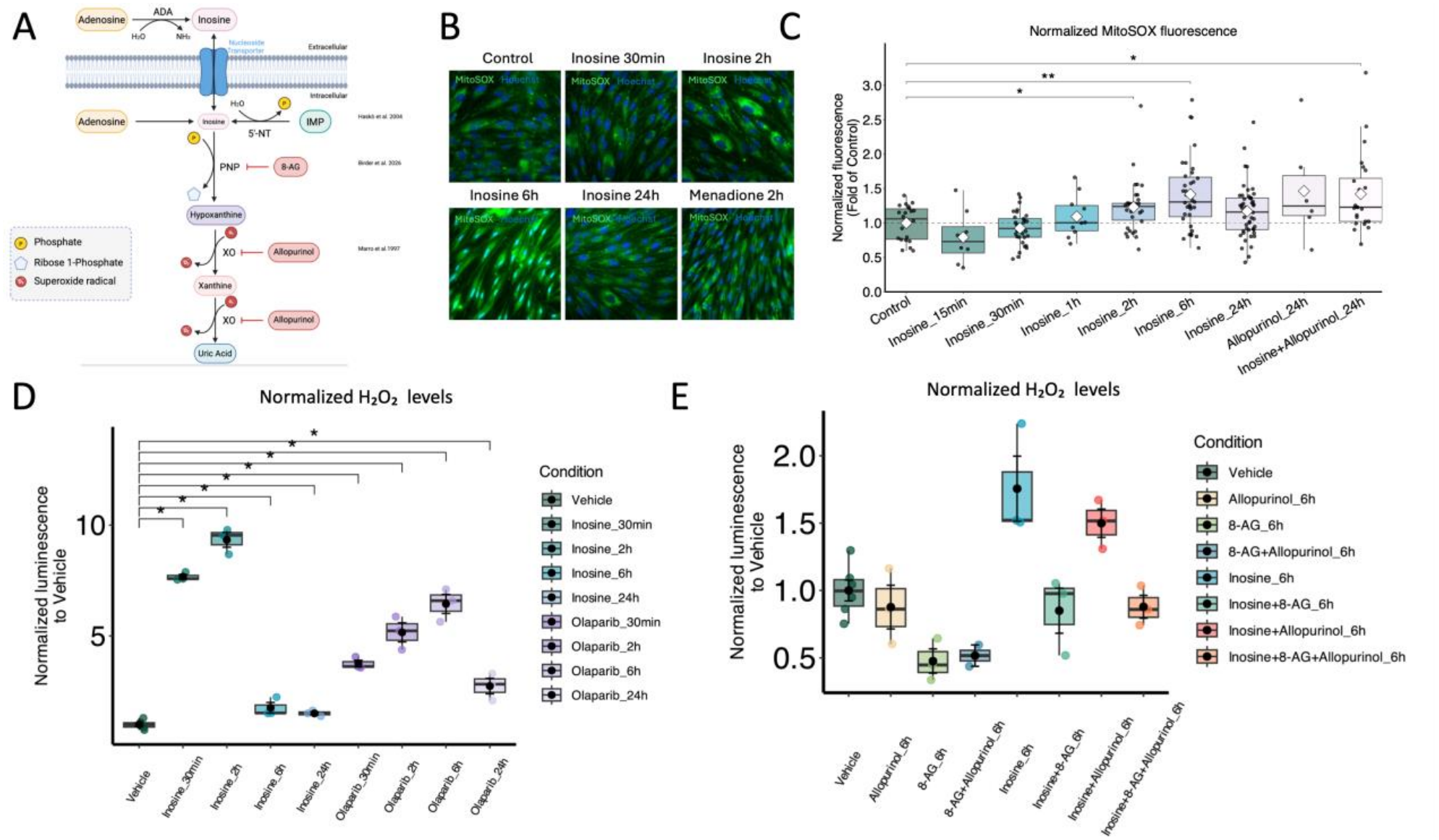
Inosine increases ROS in human fibroblast cells. (A) Schematic representation of inosine metabolism. Adenosine and IMP can be converted to inosine through the activity of adenosine deaminase (ADA) and 5′-nucleotidase (5′-NT), respectively. Inosine is then cleaved by purine nucleoside phosphorylase (PNP) to form hypoxanthine, which is further metabolized by xanthine oxidase (XO), generating superoxide radicals. (B) MitoSOX staining of CCD1 fibroblasts treated with inosine (1 mM) for different durations (30 min, 2 h, 6 h, and 24 h), with menadione-treated cells used as a positive control. (C) Quantification of MitoSOX fluorescence signal, with significant comparisons indicated. (D) Relative H₂O₂ levels measured by luminescence in CCD1 fibroblasts treated with inosine (1 mM) or olaparib (100 μM) over time (30 min, 2 h, 6 h, and 24 h). (E) Relative H₂O₂ levels in CCD1 fibroblasts treated with inosine (1 mM, 6 h) in the presence or absence of 8-AG (PNP inhibitor) or Allopurinol (XO inhibitor).

Inosine produced a modest, late increase in mitochondrial superoxide (MitoSOX), reaching significance only at 2 h and 6 h (Fig. 8B, C). The effect on cellular H₂O₂ was more pronounced: the ROS-Glo signal rose sharply with inosine, peaked at 2 h (∼9-fold over vehicle), remained elevated at 6 h and returned toward baseline by 24 h (Fig. 8D). Co-treatment with the PNP inhibitor 8-AG abolished this increase (inosine, 1.76-fold vs. inosine + 8-AG, 0.86-fold; Fig. 8E). By contrast, the XO inhibitor allopurinol, used at 1 mM, only marginally reduced the inosine-driven signal (1.5-fold) and did not restore it to vehicle levels. The combination of 8-AG and allopurinol was indistinguishable from 8-AG alone (0.88-fold), and allopurinol likewise failed to reduce the MitoSOX signal (Fig. 8C). 8-AG also lowered basal H₂O₂ in the absence of inosine (0.47-fold), indicating that PNP activity contributes to the resting oxidative tone of these cells. Olaparib alone also increased the ROS-Glo signal at 2–6 h. Because olaparib does not enter this pathway, this likely reflects an effect of olaparib itself on cellular redox state, as previously described by Wang et al., 2022 [42], rather than purine catabolism.

Together, these data place the source of inosine-derived H₂O₂ at or downstream of PNP but provide no evidence that XOR is the proximal generator in this cell type. Inosine is therefore metabolically active in human fibroblasts and raises cellular H₂O₂ in a PNP-dependent manner. This offers a mechanistic explanation for the DNA strand damage induced by inosine alone and for its failure to protect against an additional oxidative challenge.

### 2.10 8-AG reverses inosine-induced purine metabolite changes

To verify the metabolic route of inosine-derived H₂O₂, we profiled intracellular metabolites by positive-mode untargeted mass spectrometry in human fibroblasts treated with vehicle (V), inosine (I; 1 mM), 8-AG (A; 100 µM), or inosine + 8-AG (IA) (n = 4 per group). Principal component analysis separated the four treatment groups, with PC1 (37.2% of total variance) and PC3 (13.0%) together providing the clearest separation (Fig. 9A). Among the purine metabolites detected, inosine treatment increased intracellular hypoxanthine relative to vehicle, consistent with active PNP-catalysed conversion of inosine to hypoxanthine; co-treatment with 8-AG markedly reduced hypoxanthine and raised intracellular inosine compared with inosine alone (Fig. 9B, C). The volcano plot comparing inosine + 8-AG against inosine confirmed that hypoxanthine was among the most significantly decreased metabolites upon 8-AG co-treatment, while inosine itself accumulated (Fig. 9C). These metabolomics data provide direct biochemical evidence that 8-AG blocks the PNP reaction in human fibroblasts, preventing conversion of inosine to hypoxanthine and thereby reducing flux through the downstream XOR pathway that generates H₂O₂.

**Fig. 9.**
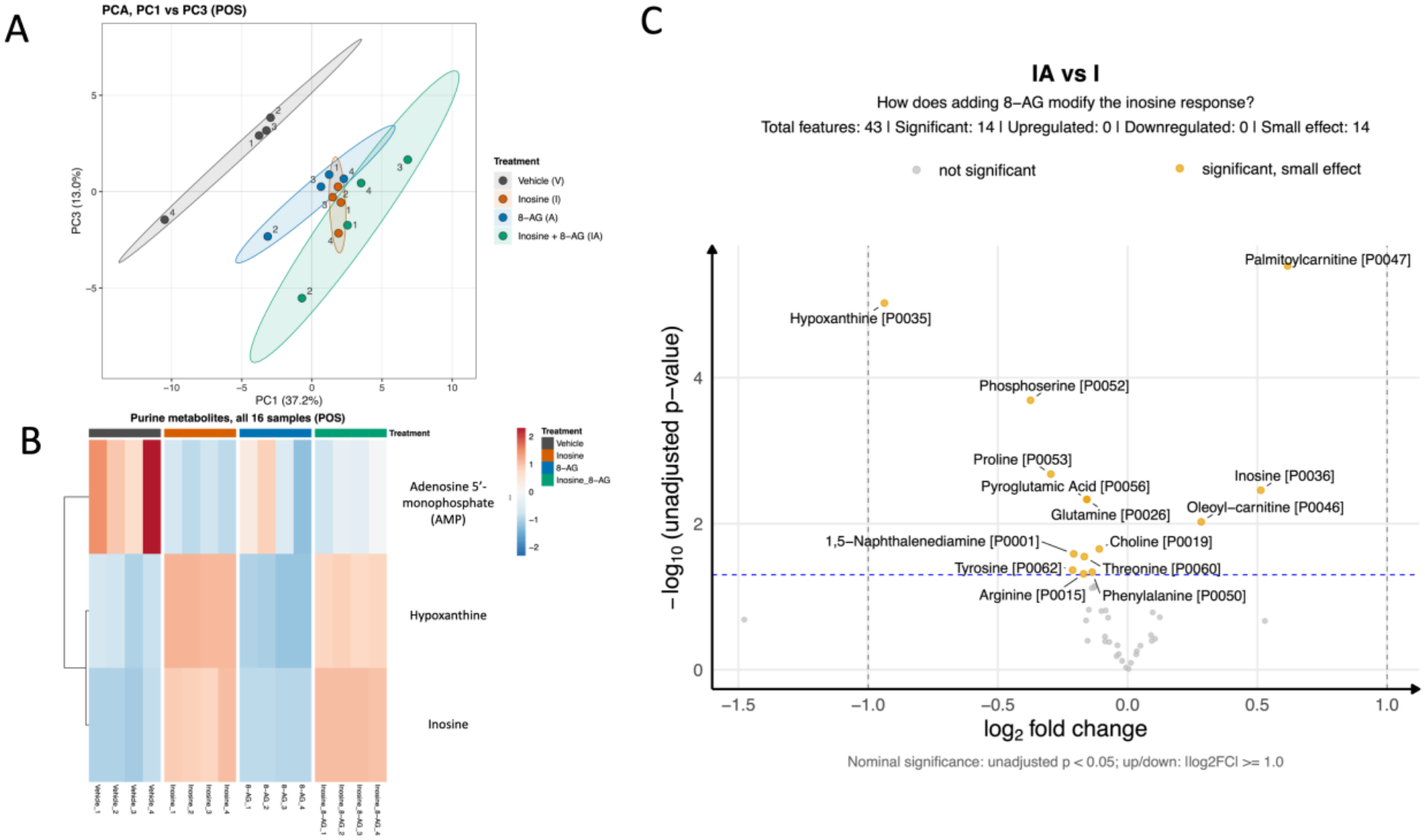
Adding 8-aminoguanine (8-AG) to inosine treatment lowers hypoxanthine and raises inosine levels in human fibroblast cells. (A) Principal component analysis (PC1 vs PC3) of positive-mode metabolite profiles from the vehicle (V), inosine (I), 8-AG (A) and inosine + 8-AG (IA) groups (n = 4 per group). Each point represents one sample, numbered by replicate. Ellipses show 95% confidence regions for each group. PC1 and PC3 explain 37.2% and 13.0% of the total variance, respectively. (B) Heatmap of the purine metabolites detected in positive mode (adenosine 5′-monophosphate, hypoxanthine and inosine) across all 16 samples. Colours show row-scaled (z-score) abundances. Rows are ordered by hierarchical clustering and columns are grouped by treatment. (C) Volcano plot comparing inosine + 8-AG (IA) with inosine (I), showing how the addition of 8-AG modifies the response to inosine. The log2 fold change (IA/I) is plotted against the −log10 unadjusted p value for the 43 metabolites measured. The horizontal dashed line marks p = 0.05 and the vertical dashed lines mark |log2 fold change| = 1. Codes in square brackets are feature identifiers.

### 2.11 Inosine induces an NRF2-driven antioxidant response without engaging DNA repair-induced gene expression

To characterise the transcriptional response underlying these phenotypes, we performed RNA sequencing on cells treated with inosine for 30 min, 1 h or 3 h relative to untreated baseline, examining NRF2 (NFE2L2) antioxidant targets [43] and DNA damage/repair genes (Fig. 10). Inosine induced significant, time-resolved upregulation of several NRF2 targets, including NFE2L2 itself, MT2A, GCLM, FTH1, FTL and SLC40A1 at 1 h, while HMOX1 showed a distinct, delayed induction reaching significance at 3 h (Fig. 10A, B). A likelihood-ratio test identified seven antioxidant genes as significantly changed overall, most shifting from repressed or unchanged at 30 min to induced by 1–3 h, indicating a coordinated but temporally staggered NRF2 program (Fig. 10B).

**Fig. 10.**
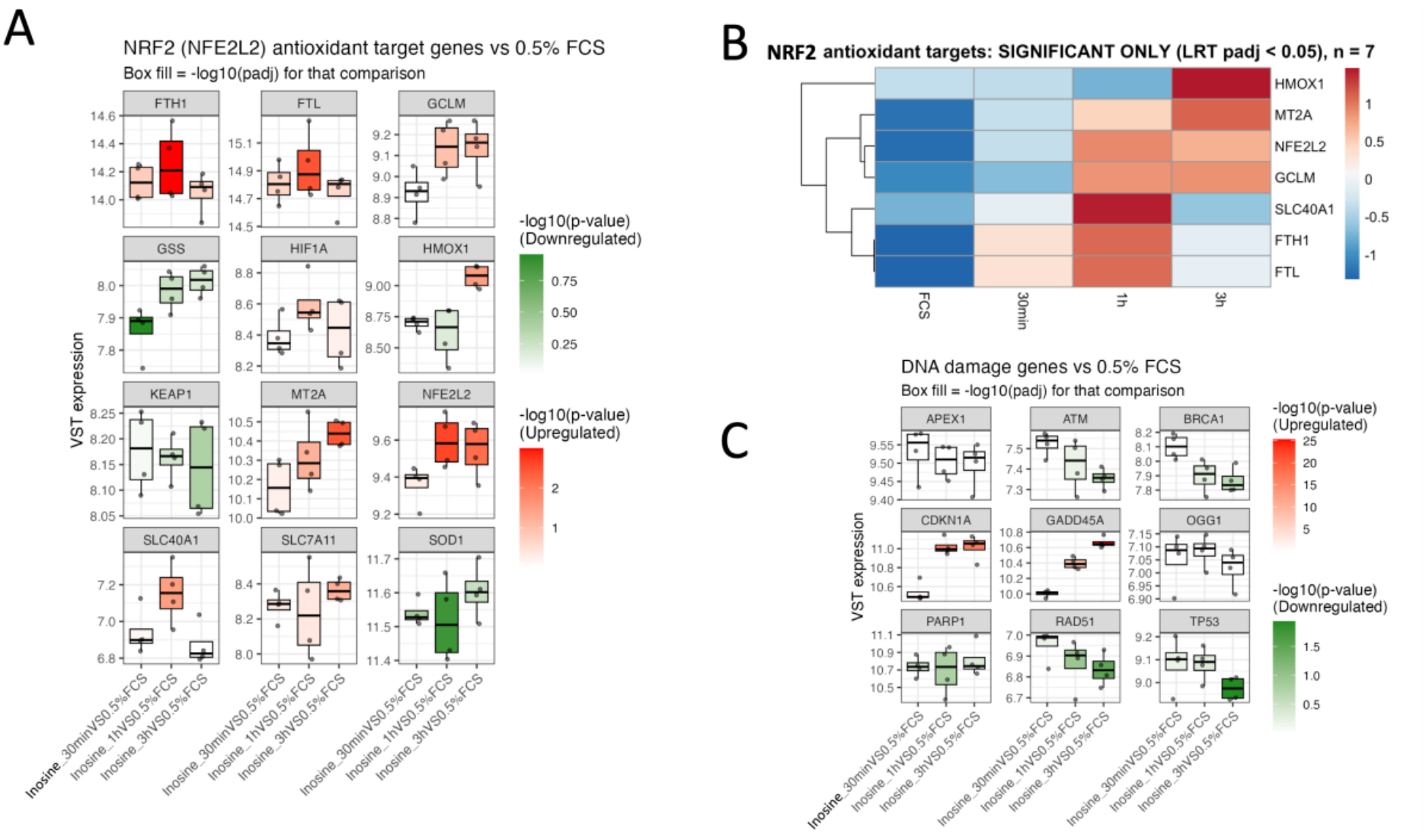
Inosine drives a time-resolved NRF2 antioxidant transcriptional response without inducing DNA repair genes. RNA sequencing was performed on cells treated with 1 mM inosine for 30 min, 1 h, or 3 h and compared to baseline control in 0.5% FCS (n = 4 biological replicates per condition). (A) Variance-stabilized transformed (VST) expression of NRF2 (NFE2L2) antioxidant target genes at each inosine time point relative to control. Box fill indicates −log10(adjusted p-value) for that pairwise comparison, colored red for upregulated genes and green for downregulated genes; individual points represent biological replicates. (B) Heatmap of the seven antioxidant target genes reaching significance by likelihood-ratio test across the full time course (LRT padj < 0.05), showing relative expression (blue = low/repressed, red = high/induced) at baseline (FCS) and at 30 min, 1 h, and 3 h after inosine treatment; genes are hierarchically clustered (dendrogram, left). (C) VST expression of DNA damage-response and repair genes at each inosine time point relative to Control, plotted and colored as in (A).

The DNA damage-response panel behaved differently, of the nine genes examined (APEX1, ATM, BRCA1, CDKN1A, GADD45A, OGG1, PARP1, RAD51 and TP53), only CDKN1A and GADD45A were significantly upregulated, both p53-assoicated stress and growth-arrest markers rather than repair effectors. BRCA1 and RAD51 were modestly downregulated at 1-3 h and ATM and TP53 at 3 h, while APEX1, OGG1 and PARP1 showed no significant change (Fig. 10C). The combination of induced CDKN1A/GADD45A with reduced BRCA1 and RAD51 is the signature of a P53/p21 growth-arrest response with reduced expression of proliferation-coupled homologous recombination genes, rather than of an induced DNA repair program; in serum-starved cells, these changes are more plausibly cell-cycle coupled than repair-specific. This divergence is the key result: inosine mounts a clear, coordinated antioxidant response through NRF2, yet does not induce DNA repair effectors.

**Error! Reference source not found.** A integrates NRF2 target-gene expression from the inosine time course with analogous data from an exogenous H₂O₂ challenge and recovery series (30 min, 1 h, 3 h and 24 h), confirming that inosine and H₂O₂ activate an overlapping NRF2-dependent transcriptional programme. The cell appears to register inosine primarily as an oxidative rather than a genotoxic stimulus, consistent with the generation of H₂O₂ (Fig. 8) and the low-level, non-lethal strand damage detected by comet assay that is evidently insufficient to trigger a transcriptional repair response.

### 2.12 Inosine activates the NRF2/ARE pathway in an ML385-sensitive manner

To confirm that inosine activates NRF2 at the transcriptional reporter level we used a stably integrated antioxidant response element–luciferase (ARE-Luc) reporter assay. We first validated the reporter by treating the cells with NRF2 activator sulforaphane (SFN; 1, 5, 10 µM) or ROS-generator menadione (MEN; 5, 10, 20 µM) for 6 h as positive controls. Both compounds induced a dose-dependent increase in ARE-Luc activity (**Error! Reference source not found.**B), with statistically significant induction at the highest concentration of each, confirming that the reporter is responsive to two very different classes of NRF2 activators (an electrophilic inducer; SFN, and a redox cycling quinone; MEN).

Inosine (1 mm) also induced ARE-Luc activity in a time-dependent fashion with significant induction detectable at 3 h and 6 h and a peak of ∼2 fold above vehicle at 12 h, subsequently returning to baseline by 24 h (**Error! Reference source not found.**D). The kinetics were very different to that of SFN (**Error! Reference source not found.**C) which showed a more gradual and sustained induction that continued to rise through to 24 h. This discrepancy can be explained by the nature of the stimulus: SFN acts directly and irreversibly on the KEAP1 cysteines, leading to sustained NRF2 release. Inosine acts indirectly via a transient H_2_O_2_ burst as a result of its catabolism (a reversible oxidative signal which goes away as the substrate is consumed). The ARE reporter and RNA-seq data together confirm that inosine activates NRF2/ARE signalling in human fibroblasts, linking the inosine-derived H_2_O_2_ burst observed by ROS-Glo (Fig. 8) to a functional NRF2 dependent antioxidant response.

**Fig. 11.**
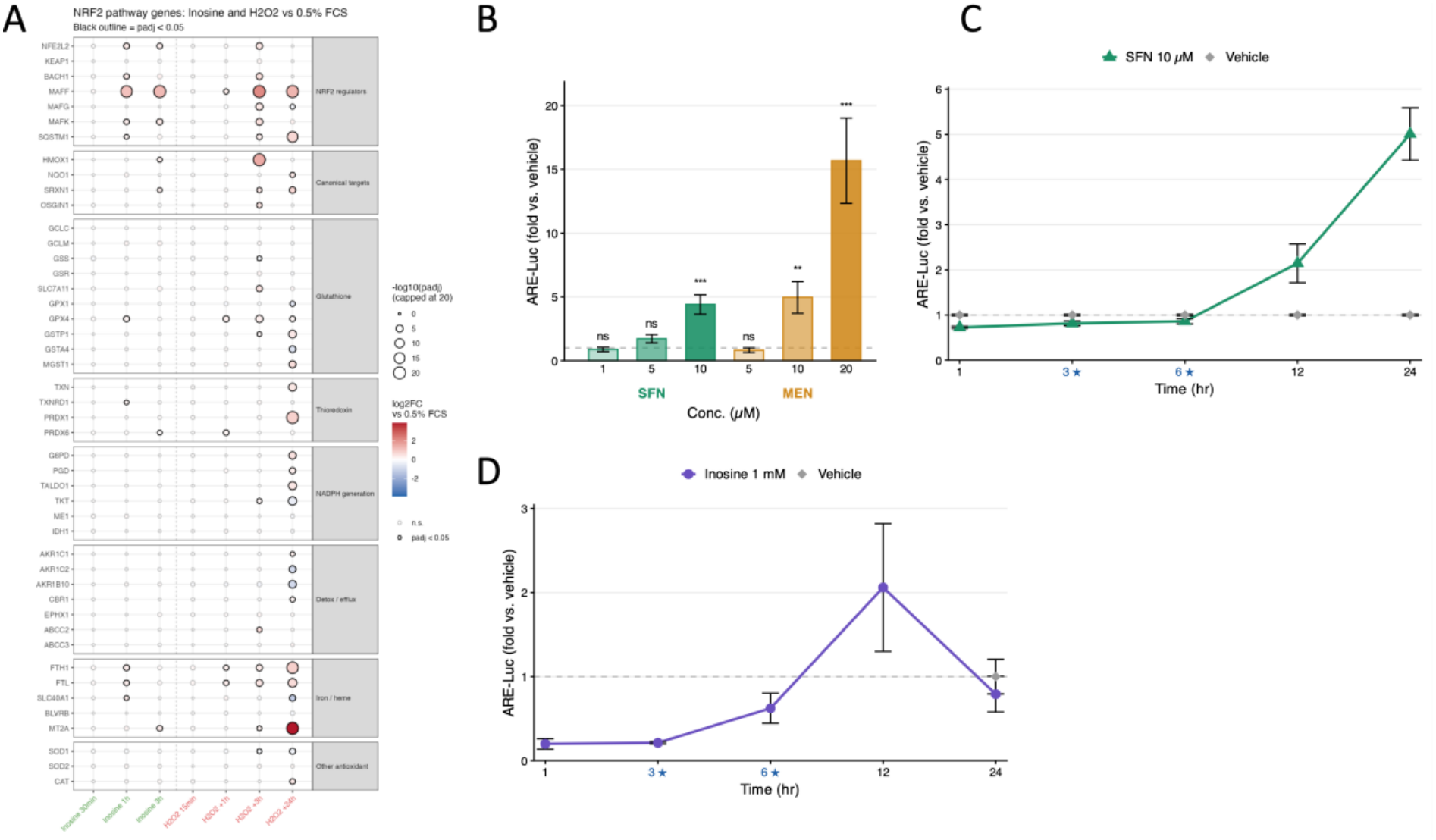
Inosine activates the NRF2/ARE antioxidant signaling pathway. (A) Expression of NRF2 pathway genes, grouped by function, after treatment with inosine (30 min, 1 h or 3 h) or H₂O₂ (250 µM, 15 min), followed by recovery in 0.5% FCS medium for 15 min, 1 h, 3 h or 24 h (H₂O₂), each compared with 0.5% FCS medium alone. Dot colour shows log2 fold change, dot size shows −log10(adjusted p-value), and black outlines mark adjusted p < 0.05. (C) ARE-luciferase (ARE-Luc) reporter activity after 6 h of treatment with sulforaphane (SFN; 1, 5 or 10 µM). (B) Time course of ARE-Luc activity after treatment with SFN (10 µM) or vehicle for 1, 3, 6, 12 or 24 h. (D) Time course of ARE-Luc activity after treatment with inosine (1 mM) or vehicle for 1, 3, 6, 12 or 24 h. In (B–D), reporter activity (firefly/Renilla luminescence) is shown as fold change relative to vehicle (dashed line). Data are mean ± SEM, n = 3. *p < 0.05, **p < 0.01, ***p < 0.001, ****p < 0.0001 versus vehicle (two-sided Welch’s t-test on log10-transformed values); ns, not significant. ★ in (B, C) denotes timepoints matched to RNA-seq (3 h) and alkaline comet assay (6 h).

## 3. Discussion

Using human and murine fibroblasts and a multivariate comet-assay pipeline benchmarked against a defined repair time course and a genetic PARP1 control, we find that inosine does not confer net protection against H₂O₂-induced DNA damage. Rather, our results point toward low-level DNA-damaging effects of inosine. This held whether inosine was given before damage, during recovery, or both, across two species, and in a *Parp1*-KO background, indicating a PARP1-independent mode of action. Inosine did not accelerate the intrinsic resolution of damage, nor did it alter apoptosis or cell-cycle distribution at the time points assessed. However, inosine was metabolically active in CCD1 cells: it raised cellular H₂O₂ through PNP-dependent purine catabolism, an effect abolished by 8-aminoguanine, but only marginally reduced by allopurinol, placing the source for inosine-induced ROS at or downstream of the PNP step rather that at xanthine oxidase. Additionally, inosine induced a coordinated NRF2 antioxidant transcriptional program, indicating that its contribution to intracellular ROS was sufficient to induce oxidative stress responses.

Direct evidence for this mechanism now comes from untargeted metabolomics (Fig. 9). Inosine raised intracellular hypoxanthine relative to vehicle, consistent with active PNP-catalysed phosphorolysis. Co-treatment with 8-AG suppressed hypoxanthine and caused inosine to accumulate, the signature of selective PNP blockade, and these changes dominated the principal component analysis. Because hypoxanthine is the proximal substrate for XOR, its depletion explains the near-complete abolition of inosine-driven H₂O₂ by 8-AG (Fig. 8). Allopurinol, however, reduced H₂O₂ only marginally even at 1 mM, and 8-AG lowered H₂O₂ below vehicle levels without added inosine, indicating baseline PNP-dependent H₂O₂ production. This may reflect scarce catalytically active XOR in fibroblasts, which can lack the molybdenum cofactor [44]; an allopurinol-insensitive, FAD-site oxidase activity of XOR [45]; or a metabolic contribution from ribose-1-phosphate, which feeds glycolysis and the pentose phosphate pathway [24] and could account for the late rise in mitochondrial superoxide (Fig. 8C). Measuring urate and hypoxanthine in conditioned medium and silencing XDH would distinguish these possibilities.

In our design, olaparib serves an important control function. Olaparib delayed the resolution of oxidative DNA damage (Fig. 4) and suppressed PARylation (Fig. 7A, B), and this retention was lost in *Parp1*-KO cells (Fig. 4B, C), demonstrating that our pipeline is able to detect genuine, PARP1-dependent repair perturbations. The inosine-null effect is therefore unlikely to reflect an insensitive assay and hints at three distinct mechanisms of action. First, the dose-response experiment showed damage retention only at 100 µM olaparib (Fig. 3D), a supra-pharmacological concentration [38], so the on-target claim rests principally on the genetic wild-type-versus-KO comparison rather than on dose-dependence. Second, residual PAR was observed in Parp1-KO cells (Supplementary Fig. 4B), indicating ongoing PARP2 or other-PARP activity [39], which may also explain the residual olaparib effect seen in the KO background (Fig. 5B, C) and the divergence still detectable at 1 h in Fig. 4C. Third, because olaparib traps PARP1 on DNA and thereby generates strand breaks in its own right [37], the 24 h olaparib experiment (Fig. 3 C) is confounded by the compound’s intrinsic genotoxicity; the clean evidence for repair inhibition comes from the 1–2 h recovery experiments in which olaparib alone did not differ from control (Fig. 4B).

Together, our results refine, rather than contradict, our earlier report that inosine attenuated the oxidative DNA-damage response in the bladder after spinal cord injury, including reduced comet damage in rat bladder fibroblasts exposed to 50 µM H₂O₂ [29]. Several differences plausibly account for the divergent outcomes. First, oxidative load: we used 250 µM H₂O₂, a five-fold higher dose that may have left little headroom for a protective effect, and the alkaline assay was close to saturation in these conditions (Fig. 1 C). Second, cell context matters: rat bladder mesenchymal cells differ from human dermal-type and murine ear fibroblasts in purine-handling enzyme expression and baseline redox tone. Our own data further suggest that fibroblasts may be a particularly unfavourable setting in which to observe urate-mediated protection, since generating urate from hypoxanthine requires catalytically active XOR [44]. Third, and most relevant mechanistically, the net effect of inosine depends on the balance between its antioxidant terminal metabolite urate and the pro-oxidant catabolic steps that precede it [10, 27, 28, 33, 34, 46]. Our demonstration that inosine generates PNP-dependent H₂O₂ in human fibroblasts identifies a concrete redox liability that could offset an antioxidant or repair-supporting action, yielding a neutral net effect on DNA damage. This is consistent with the emerging view that bladder and urothelial homeostasis reflect a balance between tissue-protective and tissue-damaging purines, with PNP as the pivotal node [32, 33].

A direct prediction follows: if inosine-derived ROS masks its protective effect, inhibiting the PNP-dependent catabolic cascade during oxidative challenge should unmask net protection in the comet assay. Our finding that 8-AG abolishes inosine-driven H₂O₂ (Fig. 8E) makes this experiment feasible and, in our view, represents the key next step. We did not directly test whether blocking inosine-driven ROS alters its genoprotective capacity, i.e. whether the ROS response is mechanistically linked to the observed DNA-damage or represents a parallel cellular response remains to be resolved.

The transcriptional data suggest a more specific framing than simple failure to protect from DNA damage. Inosine elicited a clear, time-resolved NRF2 program. NFE2L2 itself was upregulated approximately two-fold, alongside MT2A, GCLM, FTH1, FTL, SLC40A1 and, with delayed kinetics, HMOX1, while no DNA repair effector gene was induced; the only significant upregulation in this panel was the p53-associated arrest markers CDKN1A and GADD45A, accompanied by modest reductions in BRCA1 and RAD51 (Fig. 10). In other words, cells register inosine as an oxidative rather than a genotoxic stimulus and respond accordingly. This is the signature of a low-dose adaptive response. Sub-lethal oxidative challenge is well established to induce a protective state rather than injury: H₂O₂ pre-treatment confers adaptation to subsequent oxidative stress in mammalian cells, and this response is conserved in *C. elegans* and *Drosophila*, in each case depending on Nrf2 (or its SKN-1 and CNC-C orthologs) and on upregulation of the 20S proteasome [35]. Comparable preconditioning by ROS has been described in cardiovascular systems [47], and low-dose ionizing radiation is protective in vitro and in vivo through analogous adaptive mechanisms [48, 49]. Schumacher has argued that sub-lethal, transcription-blocking DNA damage is the trigger for hormetic responses in ageing [50]; more broadly, biphasic dose responses of this kind are a general feature of adaptive stress biology [36].

Seen through this lens, inosine occupies an unusual position, where it is not an exogenous stressor but an endogenous metabolite that, through its own catabolism, supplies a continuous low-grade oxidative stimulus. It provides the poison and thereby keeps the system alert. The phenotype we observe: measurable but modest DNA damage, no apoptosis, no cell-cycle arrest, no PARylation above baseline, no repair-gene induction, but robust NRF2 activation, is what a sub-lethal conditioning stimulus would be expected to produce. On this reading, inosine is better described as a PARP1-independent modulator of the cellular redox set-point than as an antioxidant or a repair inhibitor. The damage it induces in not lethal, and its principal effect may be to raise antioxidant response rather than to alter DNA repair capacity directly. We emphasise, however, that we observed the stimulus and the adaptive transcriptional response, not the adaptation itself: hormesis is properly defined by a demonstrated protective outcome or a biphasic dose-response, and we did not test whether inosine pre-exposure confers resistance to a subsequent challenge. The hormetic interpretation is therefore a hypothesis generated by these data rather than a conclusion established by them.

Functional evidence supporting this interpretation comes from the ARE-luciferase reporter assay (**Error! Reference source not found.**). Inosine induced ARE-driven luciferase activity above vehicle in a time-dependent manner. This confirms that NRF2 is the transcription factor responsible and rules out NRF2-independent explanations for the ARE activation. The kinetics of inosine-driven NRF2 activation were, however, clearly distinct from those of sulforaphane, a canonical electrophilic NRF2 activator: inosine produced a transient induction that peaked at approximately two-fold by 12 h and had resolved to baseline by 24 h, whereas sulforaphane drove a progressive increase that was still rising at 24 h. This difference is itself mechanistically informative. Sulforaphane modifies KEAP1 cysteines covalently and essentially irreversibly, so NRF2 release persists for as long as the modified protein does. An indirect, substrate-limited redox signal would instead be expected to subside once the available inosine pool is consumed and the resulting H₂O₂ is buffered by the very antioxidant programme it induced. The transient, self-resolving profile we observe is therefore more consistent with inosine acting through reversible redox signalling than through direct electrophilic modification of KEAP1. Together, the RNA-seq time course (Fig. 10), the ARE reporter data (**Error! Reference source not found.**), and the metabolomics (Fig. 9) cohere into a single mechanistic picture: PNP-dependent catabolism of inosine generates H₂O₂, which acts as a KEAP1-oxidising signal to liberate and activate NRF2, triggering an antioxidant transcriptional programme. Notably, within the H₂O₂ recovery time course (Fig. 10) glutathione biosynthesis and metabolism genes emerge as the most prominently induced cluster at 24 h, a timing that aligns with the known kinetics of cellular redox homeostasis restoration after acute oxidative challenge. This delayed but coordinated upregulation of the glutathione system is a hallmark of productive NRF2 activation, and indicates that the antioxidant transcriptional response is not only NRF2-dependent but also temporally appropriate and adaptive.

This interpretation also bears on the tissue context. Podmolíková and colleagues showed that irradiation of the rat urinary bladder attenuated LPS-driven immune activation while simultaneously potentiating oxidative stress and reducing NRF2 expression, illustrating that in the bladder the relationship between oxidative burden, NRF2 signaling and tissue outcome is neither monotonic nor uniformly protective [51]. The bladder’s molecular landscape is, moreover, not static across disease states. In obstruction-induced bladder dysfunction, urodynamically distinct functional stages are accompanied by distinct transcriptional and miRNA-regulated network signatures, with cytokine, immune and TGF-β-driven programmes becoming progressively more prominent as the organ shifts from compensated overactivity toward underactive or acontractile states [52]. A metabolite whose net effect depends on the balance between pro-oxidant catabolic flux and antioxidant capacity would therefore not be expected to act uniformly across these stages, and the same PNP-dependent H₂O₂ burst could plausibly be conditioning in a compensating bladder and injurious in a decompensated one. Whether inosine-driven, PNP-dependent ROS acts as a conditioning stimulus or as net injury is therefore likely to depend on the dose, the duration of exposure, and the redox reserve of the tissue in question, which may be why the outcome differs between the injured bladder in vivo and fibroblasts challenged with a saturating oxidative dose in vitro.

Several technical limitations qualify these conclusions. First, comet-level measurements are not independent; to avoid pseudoreplication we re-analysed key comparisons at the biological-replicate level (Methods 2.6). Second, denoising removed a non-trivial fraction of values (up to ∼31% for some features; Supplementary Fig. 3), and because the criterion is applied within condition it preferentially removes the high-damage tail; we therefore confirmed the principal comparisons on undenoised data (Supplementary Fig. 7). Third, the work was performed entirely in vitro, and viability controls were measured at 1 h; matched data at 24 h would improve interpretation. Fourth, the RNA-seq time course extends only to 3 h, so we cannot detect whether a delayed repair-gene response follows the NRF2 program, and the transcriptional panels were restricted to a pre-specified gene set rather analysed genome wide. Fifth, we did not measure urate or hypoxanthine accumulation and therefore cannot state whether catalytically active XOR is present in these cells. Finally, and most importantly, the study does not establish whether inosine-derived ROS is causally responsible for the absence of genoprotection, nor whether the NRF2 response it induces is functionally protective against subsequent challenges. Both are directly testable: the former by inhibition of the inosine catabolic pathway during oxidative challenge, the latter by an inosine-preconditioning design after which cells are challenged with a smaller H₂O₂ dose and assessed after recovery.

## 5. Conclusion

Inosine is metabolically active and leads to the generation of hydrogen peroxide through the PNP-dependent purine catabolism. Moreover, inosine did not confer net protection against H₂O₂-induced DNA damage in human and murine fibroblasts, nor did we find evidence that it accelerated the resolution of DNA lesions, while the PARP inhibitor olaparib clearly impaired damage clearance. Rather than acting as a straightforward antioxidant, inosine imposes a low-level, PARP1-independent oxidative burden that activates a coordinated NRF2 program while leaving repair gene expression, PARylation and viability essentially unchanged. This profile is consistent with a conditioning, hormetic-type stimulus; inosine supplies its own mild oxidative challenge and thereby keeps the cellular stress-response machinery primed. Whether this adaptive state translates into protection is context dependent. We identify the PNP step of purine catabolism as determinant of whether inosine is net protective or net pro-oxidant and show that under a saturating oxidative challenge the pro-oxidant arm dominates. Defining the conditions under which the conditioning effect prevails and testing whether inosine pre-exposure confers resistance to a subsequent insult will be essential for validating inosine as a therapeutic antioxidant.

## 4. Materials and Methods

### 4.1 Cell culture and treatments

Human CCD1 fibroblasts (CCD-1112Sk, ATCC ® CRL-2429TM; a human neonatal foreskin-derived dermal fibroblast line) were cultured in DMEM supplemented with 10% (v/v) fetal bovine serum and 1% penicillin–streptomycin at 37 °C in 5% CO₂. For all experiments, cells were serum-starved (0.5% (v/v) FCS) for 24 h prior to treatment. Oxidative DNA damage was induced with hydrogen peroxide (H₂O₂; 250 µM final concentration; Sigma-Aldrich, H1009) for 15 min at 37 °C. Inosine (Sigma-Aldrich, I4125) was applied at 100 µM, 200 µM or 1 mM, either as a 24 h pretreatment before H₂O₂, as a post-treatment during recovery after H₂O₂, or as combined pre- and post-treatment, as detailed in each figure schematic. To account for inosine half-life, pretreatment was performed with inosine added three times at 15-min intervals at the beginning of the pretreatment (t = 0, 15, and 30 min) and twice more at 15-min intervals at the end of the 24 h period. Olaparib (0.1–100 µM; Selleck Chemicals, S1060) was used as a DNA repair inhibition (PARP1 inhibitor) control; the highest concentration (100 µM) substantially exceeds clinical plasma exposure (steady-state Cmax = 10 µM at 300 mg b.i.d. [38]) and is therefore used here as a pharmacological tool rather than a physiologically relevant dose. In mechanistic experiments, PARG inhibitor (Biotechne, PDD 00017273) was added in culture medium at 100 nM; the xanthine oxidase inhibitor allopurinol and the purine nucleoside phosphorylase inhibitor 8-aminoguanine (8-AG) were used at 1 mM and 200 µM respectively; menadione (Sigma-Aldrich, M5625) 100 µM served as a positive control for ROS induction. Allopurinol and 8-AG were dissolved in 0.1 M NaOH, and all treatment and control wells received an equal volume of the corresponding vehicle.

### 4.2 Primary murine fibroblast isolation

Primary cells were isolated from mice that had been used in previously approved experiments and not specifically sacrificed for the purpose of fibroblast isolation. All animal experiments were conducted in accordance with national regulations and approved by the local Veterinary Commission for Animal Research, under license number BE137/2022. Fibroblasts were isolated from ear tissue as described in Khan et al. 2016 [53] and cultured in RPMI-1640 supplemented with 10% (v/v) fetal bovine serum and 1% penicillin–streptomycin at 37 °C in 5% CO₂. Donor mice were either homozygous B6.129S1-Parp1tm1Zqw/J (PARP1-knockout), where the loss of PARP1 protein was confirmed by Western blot (Supplementary Fig. 4A), or wild-type littermates. For all experiments, cells were serum-starved for 24 h prior to the start of the experiment.

### 4.3 Alkaline, neutral and modified comet assays

Comet assays were performed under alkaline (pH > 13) or neutral (pH 7) conditions, following established protocols [54, 55] with modifications. While the alkaline comet assay captures both single (SSBs) and double-strand DNA breaks (DSBs), the neutral comet assay preferentially detects DSBs, making it generally less sensitive [41]. Briefly, cells were embedded in low-melting-point agarose on comet slides (R&D Systems, 4250-200-03), lysed, and subjected to electrophoresis under the indicated conditions. To capture oxidized base load, we performed a modified comet assay, where lysed cells were incubated with Fpg (NEB, M0240; 8 U/ml) and Nth (NEB, M0268; 5 U/ml) enzymes for 30 min at 37°C prior to electrophoresis [41]. DNA was stained with SYBR Gold (Invitrogen, S11494) and imaged on a Nikon Eclipse Ti2-E fluorescence microscope at identical exposure settings across all conditions within an experiment. For each experimental condition, on average 100 cells were scored per slide, with 3 slides analyzed per condition, each corresponding to an independent biological replicate. For the enzyme-modified comet assay (Fig. 7C), a matched buffer-only (no Fpg/Nth) control was processed in parallel for each condition and time point.

### 4.4 Image analysis, feature extraction, and denoising

Comet images were analysed with OpenComet v1.3 (ImageJ plugin)[56], extracting Olive moment, tail length, tail DNA (%), comet area and additional features (full list in Supplementary Fig. 1). Outliers were identified and removed per feature using a within-condition criterion of ±3 median absolute deviation (MAD) around the median, applied separately to each condition x feature combination on the original measurement scale, to avoid biasing between-group comparisons. A summary of the percentage of observations removed per feature and dataset is shown in Supplementary Fig. 3. Because this criterion preferentially removes the high-damage tail of each distribution, all conclusions were verified on the undenoised data.

### 4.5 Dimensionality reduction and multivariate analysis

Principal component analysis (PCA) and Uniform Manifold Approximation and Projection (UMAP) [57] were performed on scaled comet-assay features to visualise global damage phenotypes. Feature-level discrimination between control and H₂O₂ conditions was ranked by the absolute standardized effect size (|d|), calculated as the difference in mean feature values between H₂O₂-treated and control samples divided by the standard deviation across both conditions; higher values indicate greater damage sensitivity (Supplementary Fig. 1). UMAP was used qualitatively; parameters were n_neighbors = 15, min_dist = 0.1, Euclidean distance metric, and random seed = 123.

### 4.6 Statistical analysis

Analyses were performed in R (4.3.0). Because many comets are scored per biological replicate, comet-level measurements are not statistically independent; therefore, group comparisons were performed at the level of the biological replicate, or using a mixed-effects model with comets nested within slides within biological replicates, to avoid pseudoreplication. Pairwise comparisons were performed using two-sided Wilcoxon rank-sum tests. For multi-group comparisons, p-values were adjusted for multiple testing using Benjamini–Hochberg. In time-course panels, asterisks denote comparison between treatment arms at each time point. Significance thresholds were as follows: *p < 0.05, **p < 0.01, ***p < 0.001, and ****p < 0.0001.

### 4.7 Western blotting

Cells were lysed in 100 mM Tris (pH 6.8), 20 mM EDTA, 5% SDS, supplemented with protease inhibitor cocktail (ThermoFisher, 78415). Lysates were resolved on 4–12% Tris-glycine gradient polyacrylamide gels and transferred to PVDF membranes (ThermoFisher, 88158). Membranes were blocked with 3% milk in low-salt buffer (0.15 M NaCl, 1 mM Tris-HCl (pH= 7.4) and 0.1% Tween-20) and incubated with primary antibodies (1:1000) for 4 h to overnight at 4°C. Primary antibodies included: anti-pan-ADP-ribose (PAR) binding reagent (MABE1016, Merck); rabbit anti-PARP1 (46D11, 9532S, Cell Signaling Technology); rabbit anti-histone H3 (ab1791, Abcam); rabbit anti-β-actin (8457S, Cell Signaling Technology). Following washing, membranes were incubated with the appropriate secondary antibodies (1:1000) for 1 h at room temperature PAR signal was measured using a Fusion-FX7-820 Gel Documentation system and normalised to total protein assessed by Amido Black staining or to histone H3, as indicated in each figure legend.

### 4.8 Mitochondrial superoxide measurement

Cells on coverslips were serum-starved, treated according to condition, washed in warmed HBSS, and stained with 500 nM MitoSOX Red (M36007, Invitrogen) for 20 min at 37 °C. Within two hours after washing in HBSS, cells were imaged on a Nikon Eclipse Ti2-E microscope. Fluorescence was quantified per image by subtracting the background of each image from the total fluorescence, then normalised to control. MitoSOX signal is interpreted as an indicator of mitochondrial superoxide production and is influenced by mitochondrial membrane potential.

### 4.9 Hydrogen peroxide measurement

Cellular H₂O₂ was quantified using the ROS-Glo H₂O₂ assay (G8820, Promega). Briefly, cells were seeded in white-walled, clear-bottom 96-well plates, serum-starved, and treated in 80 µL test compound in DMEM. A final concentration of 25 µM of H₂O₂ Substrate Solution (20 µl) was added 6 h before the assay endpoint. Subsequently, ROS-Glo Detection Solution was added and incubated for 20 min at room temperature. Luminescence was measured on a TECAN Reader Infinite M1000. Time labels in Fig. 8D and 8E denote the total duration of compound treatment; the H₂O₂ substrate was present for the final 6 h of treatment in every condition, so each value represents H₂O₂ accumulated over that 6 h window (or over the whole treatment period for treatments shorter than 6 h).

### 4.10 Flow cytometry: apoptosis and cell-cycle analysis

Apoptosis and necrosis were assessed by Annexin V/propidium iodide (PI) staining [ApoScreen, Cat. No. 10 010–02] according to the manufacturer’s instructions. For cell-cycle analysis, cells were fixed in 70% ethanol and stained with PI in the presence of RNase A (100 μg/ml; Invitrogen, Catalog #AM2269). Samples were acquired on a BD FACSCalibur™ Flow Cytometer and analysed with FlowJo. Gates for healthy, early apoptotic, late apoptotic and necrotic populations were set on unstained and single-stained controls. Data are from n = 3 independent biological replicates; at least 10000 events were recorded per sample.

### 4.11 DrugSeq Sequencing

Bulk 3′ RNA sequencing libraries were prepared using the MERCURIUS™ DRUG-seq Library Preparation kit (Alithea Genomics, Epalinges, Switzerland) [58] according to the manufacturer’s instructions. Cells were seeded in 96-well plates at 10’000 cells per well, serum starved, then treated and washed with PBS, snap-frozen and lysed directly in the plate. The crude lysates were reverse-transcribed using well-specific barcoded oligo-dT primers carrying a 14-nt sample barcode and a 14-nt unique molecular identifier. Barcoded cDNA was pooled, purified, treated with Exonuclease I, converted to double-stranded cDNA, tagmented with Tn5 transposase, and amplified with unique dual-index adapters by qPCR. Reads were demultiplexed, then aligned to the [GRCh38, Ensembl release 108] reference genome and counted with STARsolo (STAR v2.7.9a) [59] using the kit-specific barcode whitelist.

### 4.12 RNA-sequencing analysis

Gene-level counts were analysed in R (4.3.0) with DESeq2 [60]. Genes with fewer than 10 counts across all samples were removed prior to analysis. Samples comprised n = 4 independent biological replicates per condition (untreated baseline in 0.5% FCS, and inosine 1 mM for 30 min, 1 h and 3 h). Differential expression across the full time course was assessed with a likelihood-ratio test (LRT) comparing the full model (∼ time) with the reduced model (∼ 1); pairwise comparisons of each inosine time point against baseline were performed with the Wald test. P-values were adjusted for multiple testing using the Benjamini–Hochberg procedure and genes with adjusted p < 0.05 were considered significant. For visualisation, counts were transformed with the variance-stabilizing transformation (VST). Genes shown in Fig. 10 were selected a priori as NRF2 (NFE2L2) antioxidant target genes [43] and as canonical DNA damage-response and repair genes. Hierarchical clustering in Fig. 10B used Euclidean distance and complete linkage.

### 4.13 Untargeted metabolomics

Human CCD1 fibroblasts were seeded in 6-well plates, serum-starved for 24 h, then treated for 6 h with vehicle, inosine (1 mM), 8-aminoguanine (8-AG; 100 µM), or inosine + 8-AG (n = 4 independent biological replicates per group). For metabolite extraction, culture medium was removed, cells were washed once with PBS, and 1 mL of ice-cold methanol:acetonitrile:H₂O (4:4:2, v/v/v) was added per well. Plates were shaken manually for 30 s and incubated at −80°C for 15 min to lyse cells in situ; complete detachment was confirmed by microscopy. The solvent–cell suspension was transferred to microcentrifuge tubes and centrifuged at 16,000 g for 10 min at 4°C, reconstituted in 50 µL H₂O with vortexing and 10 min mixing, and clarified by centrifugation at 16,000 g for 10 min before transfer to LC-MS vials. LC-MS analyses were performed at the Functional Genomics Center Zurich (FGCZ). Untargeted liquid chromatography–mass spectrometry was carried out on a Thermo Vanquish Horizon UHPLC system coupled to a Thermo Exploris 480 Orbitrap mass spectrometer (Thermo Fisher Scientific) operating in positive and negative ionisation modes. Chromatographic separation used an Atlantis Premier BEH Z-HILIC column (1.7 µm, 2.1 mm × 150 mm; Waters) with a gradient of 10 mM ammonium acetate in H₂O (buffer A) and 90% acetonitrile/10 mM ammonium acetate (buffer B) at a flow rate of 0.35 ml/min. Raw data were processed with Compound Discoverer (Thermo Fisher Scientific) for peak detection, alignment and annotation; peak areas were constant-median normalised. Metabolite identities were assigned by accurate mass and confirmed by comparison with an in-house spectral library. Principal component analysis and volcano plots were generated in R.

### 4.14 ARE-luciferase reporter assay

Human fibroblasts stably expressing an NRF2/ARE-driven firefly luciferase reporter construct were seeded in white clear bottom 96-well plates (80 000 cells per well) and serum-starved for 24 h. Cells were then treated with vehicle, inosine (1 mM), or sulforaphane (SFN; 1, 5, or 10 µM) for the indicated durations (1, 3, 6, 12, or 24 h). At the end of treatment, both firefly and Renilla luciferase activities were measured sequentially using the two-step Dual-Luciferase Firefly & Renila Assay System (BPS #60683, Bioscience) on a luminescence plate reader following the manufacturer’s instructions. Values were normalised to Renilla luciferase activity and expressed relative to vehicle-treated controls. Data are presented as mean ± SEM of n = 3.

## Supplementary Materials

Supplementary Figures S1 to S7

## Acknowledgments

We thank the Functional Genomics Center Zurich (University of Zurich and ETH Zurich) for performing the LC-MS metabolomics, and both Dr. Alaa Othman and Dr. Martina Zanella for assistance with data processing.

## Ethics

All animal experiments were conducted in accordance with Swiss regulations and approved by the Veterinary Commission for Animal Research of the Canton of Bern, Switzerland, under license number BE137/2022.

## CRediT author contributions

C.B.: investigation, formal analysis, visualization, writing original draft. P. Nagar: investigation, formal analysis. N.R.: investigation. M.B.: investigation. M.M.: investigation. P. Nicholson: investigation. A.B.A.: conceptualization, review & editing. R.M.A.: conceptualization, review & editing. R.R.: review & editing. F.C.B.: review & editing. B.R.: resources, review & editing. K.M.: conceptualization, supervision, investigation, funding acquisition, writing; review & editing. A.H.G.: conceptualization, supervision, funding acquisition, writing of original draft.

## Data availability

Raw comet-assay feature tables, PARylation quantifications and the analysis code supporting this study are available at Zenodo (DOI: 10.5281/zenodo.24686381)

## Supplementary Figures

**S1.**
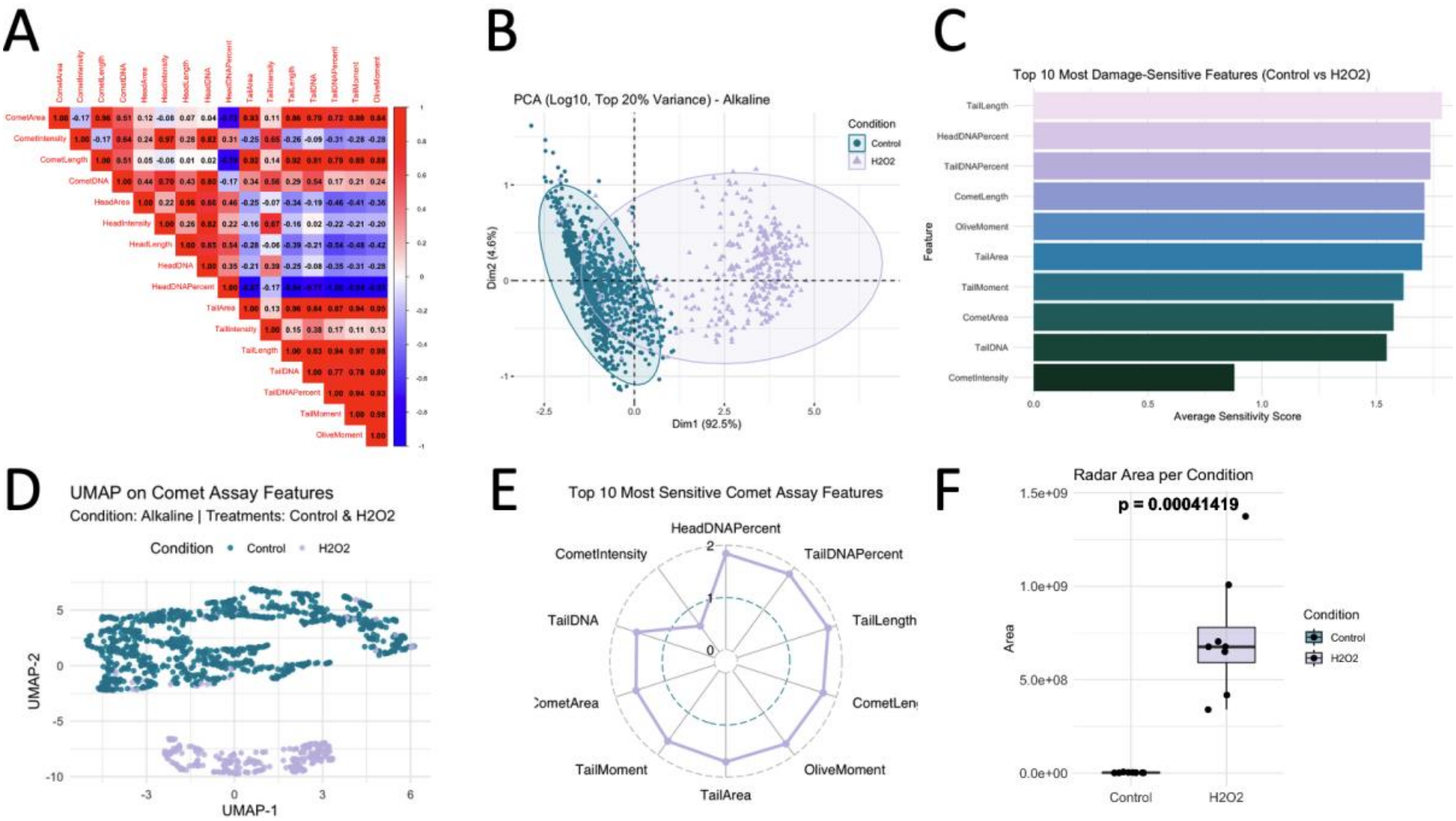
Multivariate characterization of comet assay features identifies DNA damage signatures following H₂O₂ exposure. (A) Correlation matrix showing relationships between comet assay features extracted from comet images using OpenComet. (B) Principal component analysis (PCA) of alkaline comet assay features comparing untreated control and H₂O₂-treated cells (250 µM, 15 min). (C) Ranking of the top 10 most sensitive alkaline comet assay features distinguishing control and H₂O₂-treated conditions. (D) UMAP visualization of all alkaline comet assay features showing separation between control and H₂O₂-treated cells. (E) Radar plot displaying sensitivity scores of the top 10 discriminative comet assay features. (F) Radar plot comparing feature profiles between control and H₂O₂-treated samples.

**S2.**
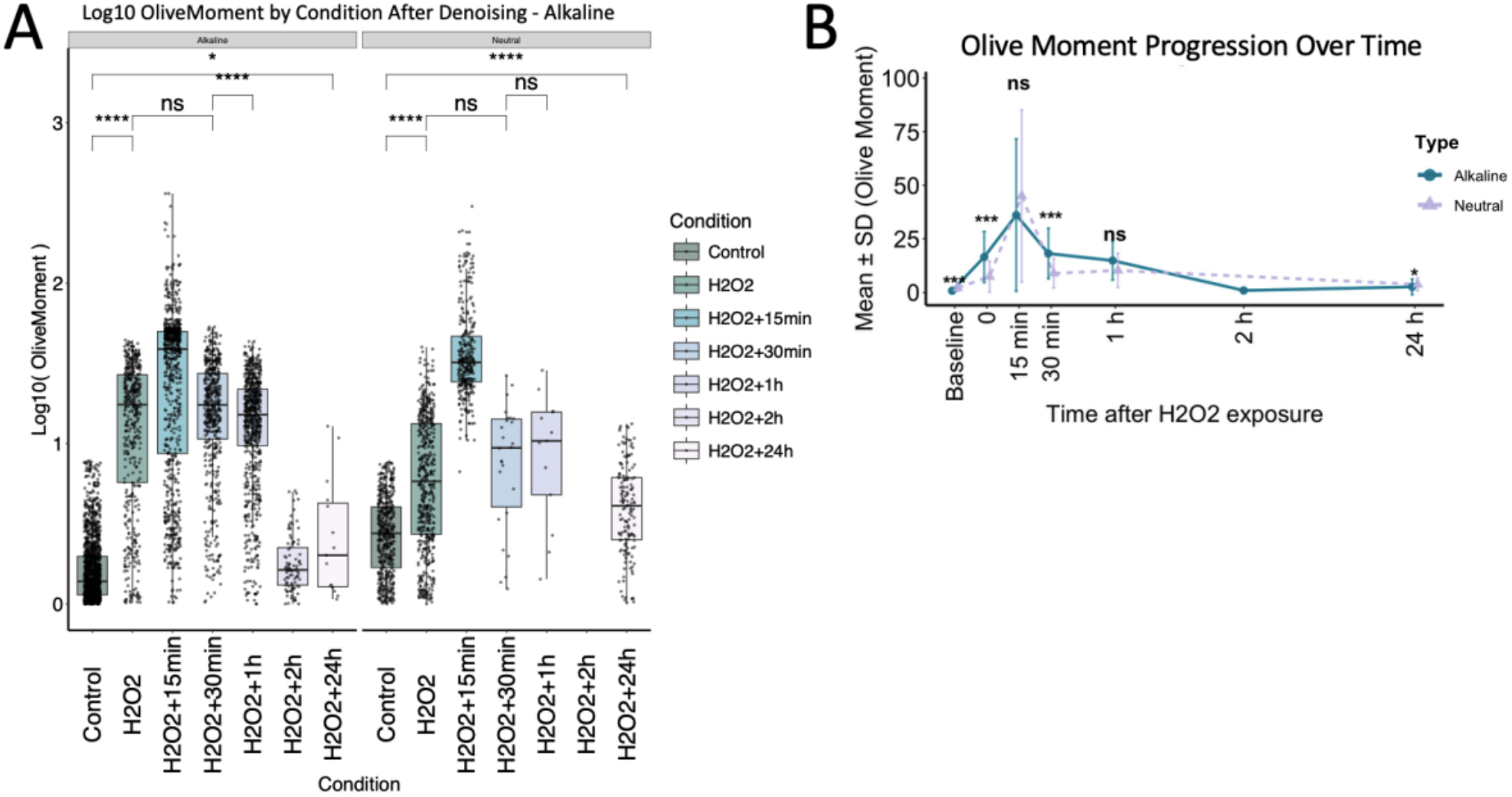
Time-dependent resolution of oxidative DNA damage following H₂O₂ exposure. (A) Quantification of DNA damage by OpenComet analysis of Olive moment (log scale) under alkaline and neutral comet conditions. CCD1 fibroblasts were exposed to H₂O₂ (250 µM, 15 min) and allowed to recover in DMEM for increasing time intervals (15 min, 30 min, 1 h, 2 h, and 24 h). Significant comparisons are indicated. (B) Time-dependent changes in Olive moment following H₂O₂ exposure. Mean ± SD values are shown from baseline to 24 h recovery. The teal line represents alkaline comet measurements, and the dashed lavender line represents neutral comet measurements.

**S3.**
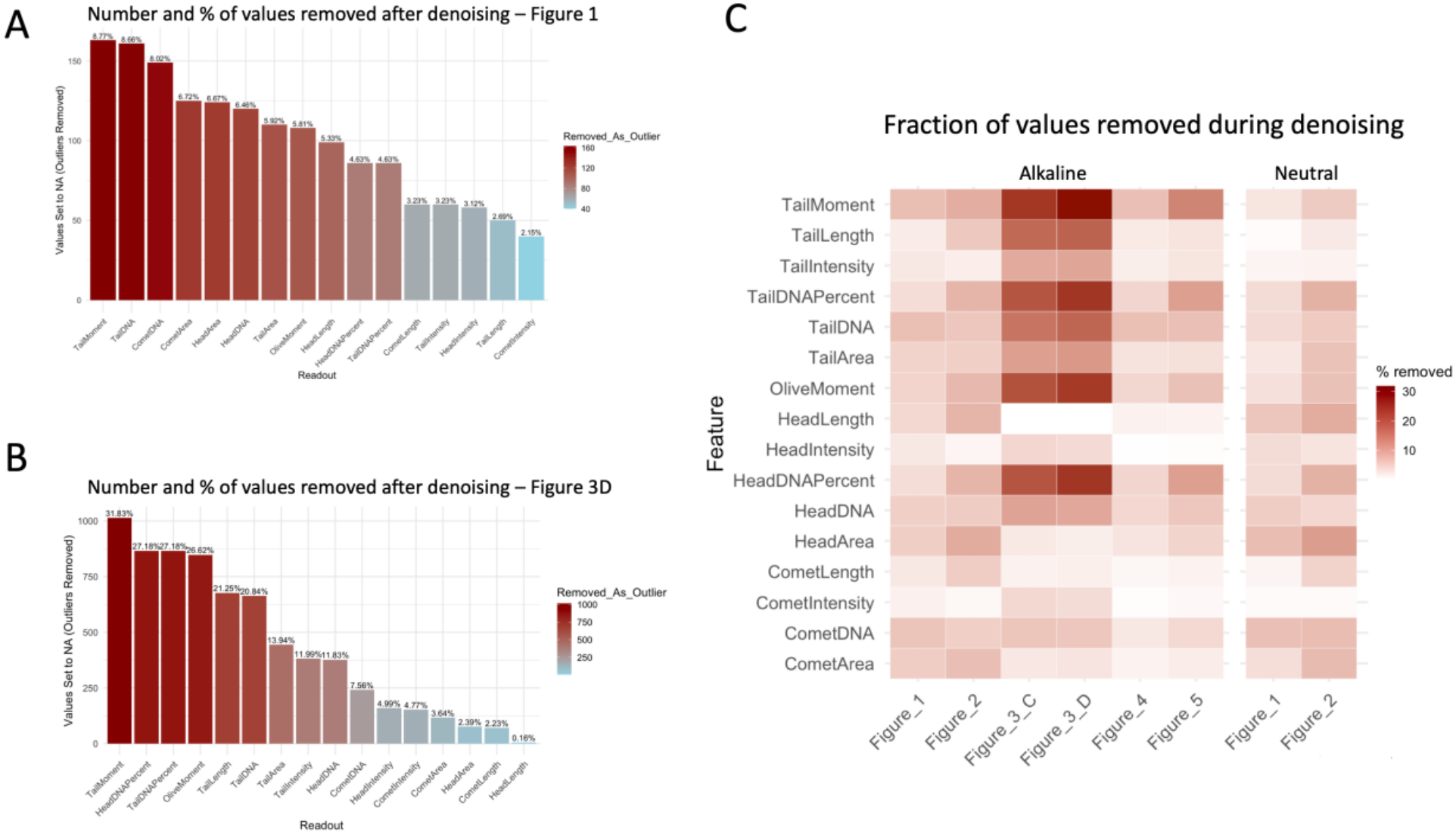
Dataset-specific impact of denoising across readouts. Panels A–B represent two independent datasets (dataset from figure 1 and 5 respectively). Bars indicate the number of values identified as outliers and removed during denoising for each readout, with color intensity reflecting the absolute number of removed values. The percentage of removed values relative to the total per readout is shown above each bar. Readouts are ranked by the number of removed values within each dataset, highlighting differences in denoising effects across datasets. (C) Heatmap showing the percentage of observations removed per feature and dataset using a within-condition ±3 MAD criterion around the median. Denoising was performed on the original measurement scale; darker shading indicates a higher fraction removed.

**S4.**
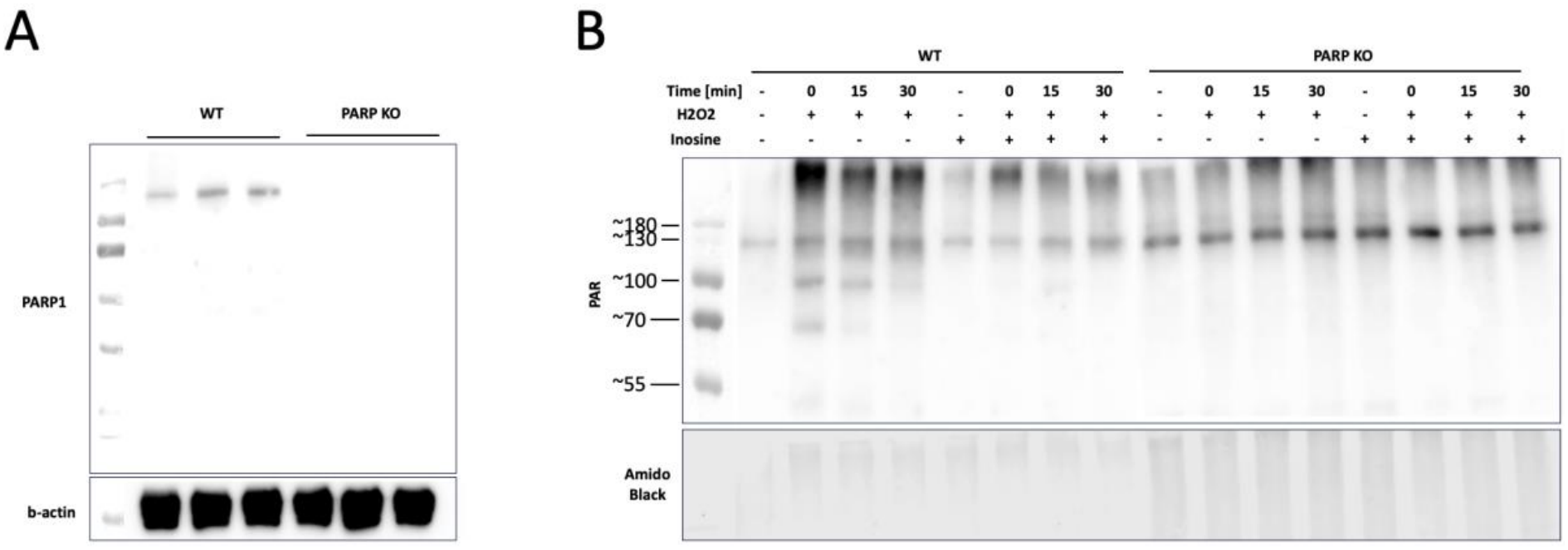
**PARylation dynamics following oxidative stress in WT and PARP-KO fibroblasts.**(A) Validation of PARP1 knockout by Western blot analysis in WT and PARP-KO fibroblasts (B). Western blot analysis of PAR levels in WT and PARP-KO mouse fibroblasts exposed to H₂O₂ (250 µM, 15 min) and recovered for 0, 15, or 30 min in DMEM or DMEM supplemented with inosine (1 mM). Data are representative of n =3 independent biological replicates.

**S5.**
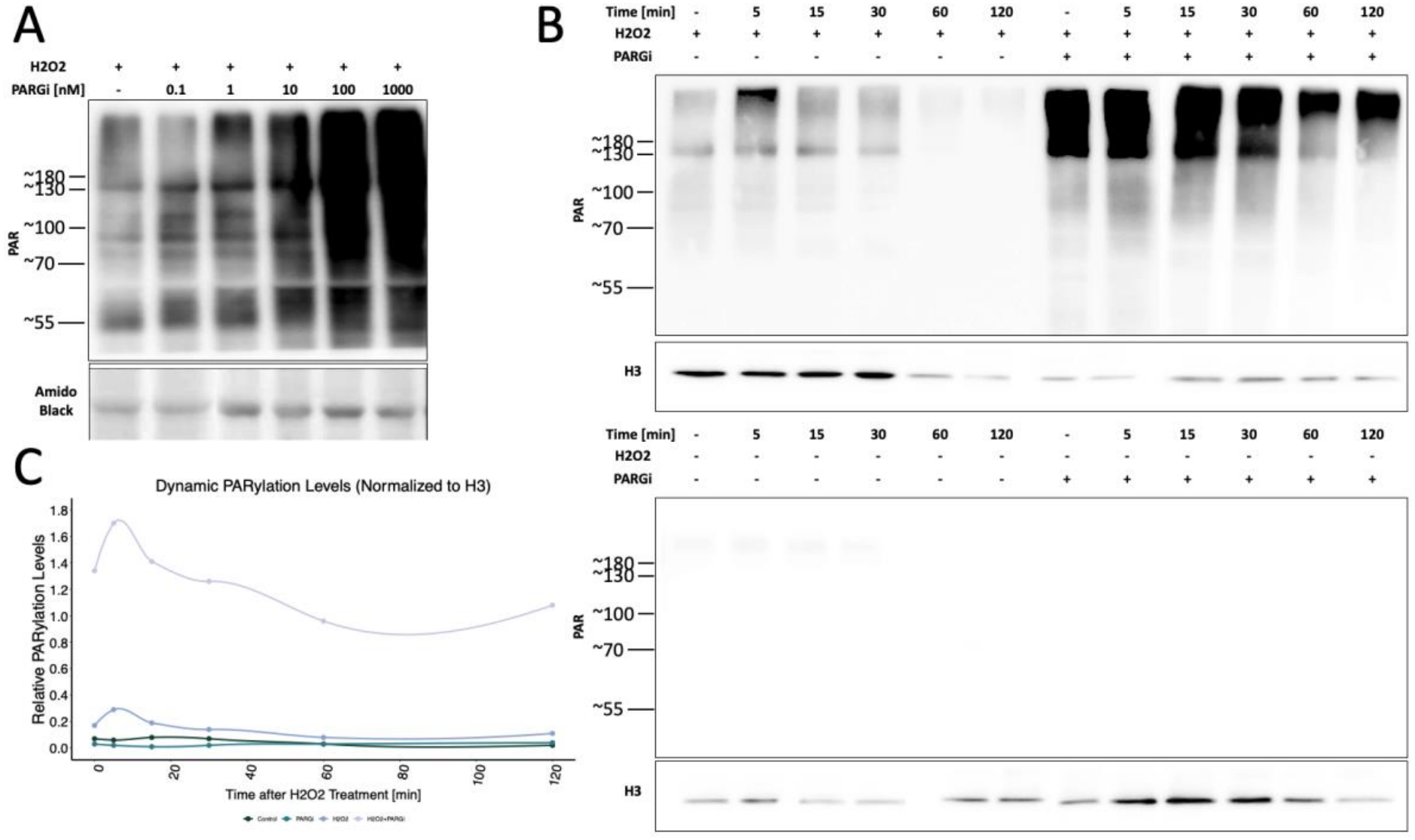
Optimization of PARG inhibition to monitor PAR dynamics following oxidative stress. (A) Western blot analysis of PAR levels in CCD1 fibroblasts exposed to H₂O₂ (250 µM, 15 min) and recovered for 30 min in DMEM supplemented with increasing concentrations of PARG inhibitor (0.1 nM–1000 nM). (B) Western blot analysis of PAR levels following H₂O₂ exposure-(upper panel) or untreated conditions (lower panel) during recovery time (0–120 min) in DMEM with or without PARG inhibitor (10 μM). (C) Quantification of PAR signal normalized to H3 levels showing PAR recovery dynamics over time in the presence of PARG inhibition. Data are representative of *n* =3 independent biological replicates. For quantification of the smear, the signal intensity was measured over the defined molecular-weight region of interest (150-80 kDa) using ImageJ. Background-subtracted integrated density was calculated for each lane and normalized to H3 protein.

**S6.**
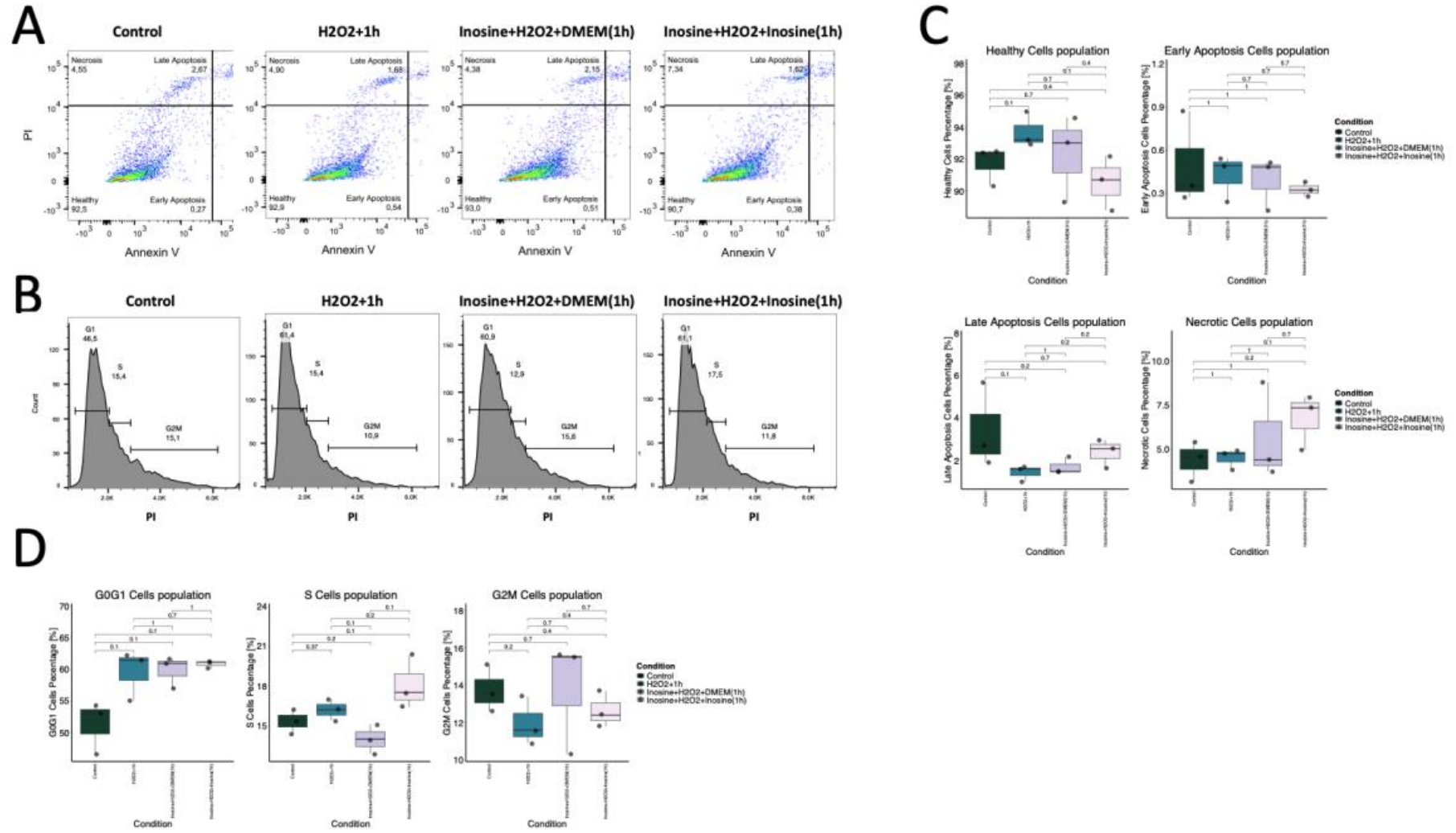
Inosine treatment does not alter apoptosis or cell cycle progression following oxidative stress. (A) Representative Annexin V/PI flow cytometry plots showing cell populations classified as healthy, early apoptotic, late apoptotic, or necrotic under indicated conditions: untreated control, H₂O₂ exposure (250 µM, 15 min) followed by 1 h recovery in DMEM, and inosine pre- and post-treatment (1 mM). (B) Representative PI staining histograms showing cell cycle distribution across G0/G1, S, and G2/M phases under the same treatment conditions. (C) Quantification of cell viability and apoptosis markers, showing percentages of healthy, early apoptotic, late apoptotic, and necrotic cells. (D) Quantification of cell cycle distribution, showing percentages of cells in G0/G1, S, and G2/M phases. No significant differences were observed between conditions.

**S7.**
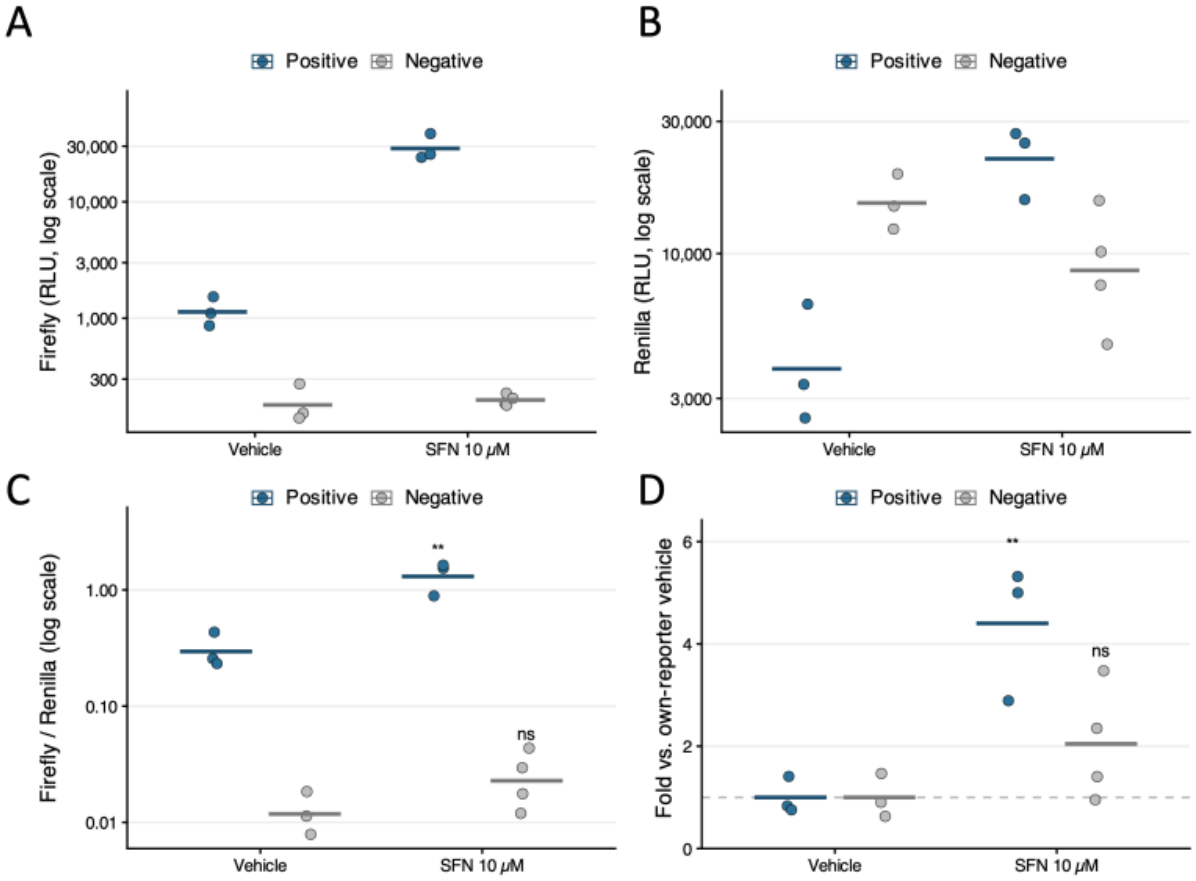
Negative-reporter control for the ARE-luciferase assay. Cells carrying the ARE reporter (Positive) or a negative-control reporter (Negative) were treated with vehicle or sulforaphane (SFN, 10 µM) for 24 h. (A) Firefly luminescence (RLU, log scale). (B) Renilla luminescence (RLU, log scale). (C) Firefly/Renilla ratio (log scale). (D) Firefly/Renilla ratio as fold change relative to the vehicle mean of the same reporter (dashed line). Dots show individual wells (n = 3 for vehicle, n = 3 for SFN with the Positive reporter and n = 4 for SFN with the Negative reporter) and bars show the mean. **p < 0.01, ns, not significant, SFN versus vehicle within each reporter (two-sided Welch’s t-test on log10-transformed Firefly/Renilla values).

