## Supplemental Data for "Rethinking inosine as an antioxidant: purine catabolism generates H₂O₂ and primes NRF2 signaling in human and murine fibroblasts"

*Corresponding author: Ali Hashemi Gheinani, ali.hashemi@unibe.ch


### Supplementary Materials:

Supplementary Figures S1 to S7

### Supplementary Figures List:



| | |
|---|---|
| **S1** | Multivariate characterization of comet assay features identifies DNA damage signatures following $H_2O_2$ exposure. |
| **S2** | Time-dependent resolution of oxidative DNA damage following $H_2O_2$ exposure. |
| **S3** | Dataset-specific impact of denoising across readouts. |
| **S4** | PARylation dynamics following oxidative stress in WT and PARP-KO fibroblasts. |
| **S5** | Optimization of PARG inhibition to monitor PAR dynamics following oxidative stress. |
| **S6** | Inosine treatment does not alter apoptosis or cell cycle progression following oxidative stress. |
| **S7** | Negative-reporter control for the ARE-luciferase assay. |

### Supplementary Figures:

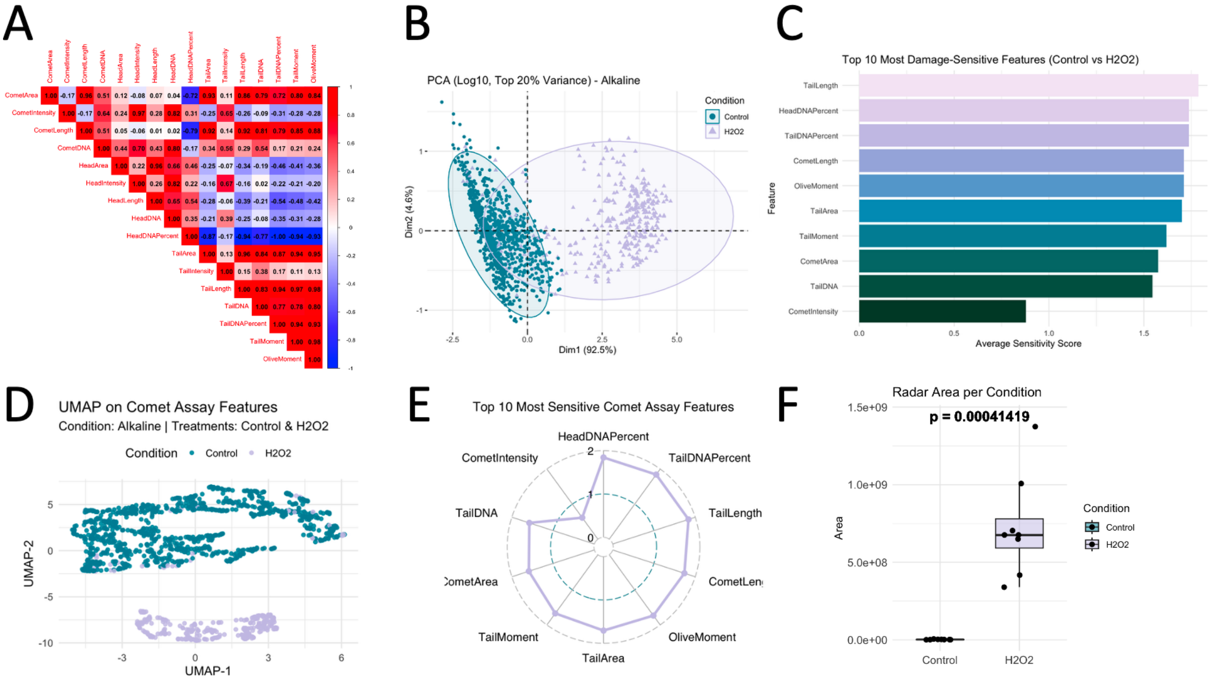



**S1. Multivariate characterization of comet assay features identifies DNA damage signatures following $H_2O_2$ exposure.**

(A) Correlation matrix showing relationships between comet assay features extracted from comet images using OpenComet. (B) Principal component analysis (PCA) of alkaline comet assay features comparing untreated control and $H_2O_2$-treated cells (250 µM, 15 min). (C) Ranking of the top 10 most sensitive alkaline comet assay features distinguishing control and $H_2O_2$-treated conditions. (D) UMAP visualization of all alkaline comet assay features showing separation between control and $H_2O_2$-treated cells. (E) Radar plot displaying sensitivity scores of the top 10 discriminative comet assay features. (F) Radar plot comparing feature profiles between control and $H_2O_2$-treated samples.

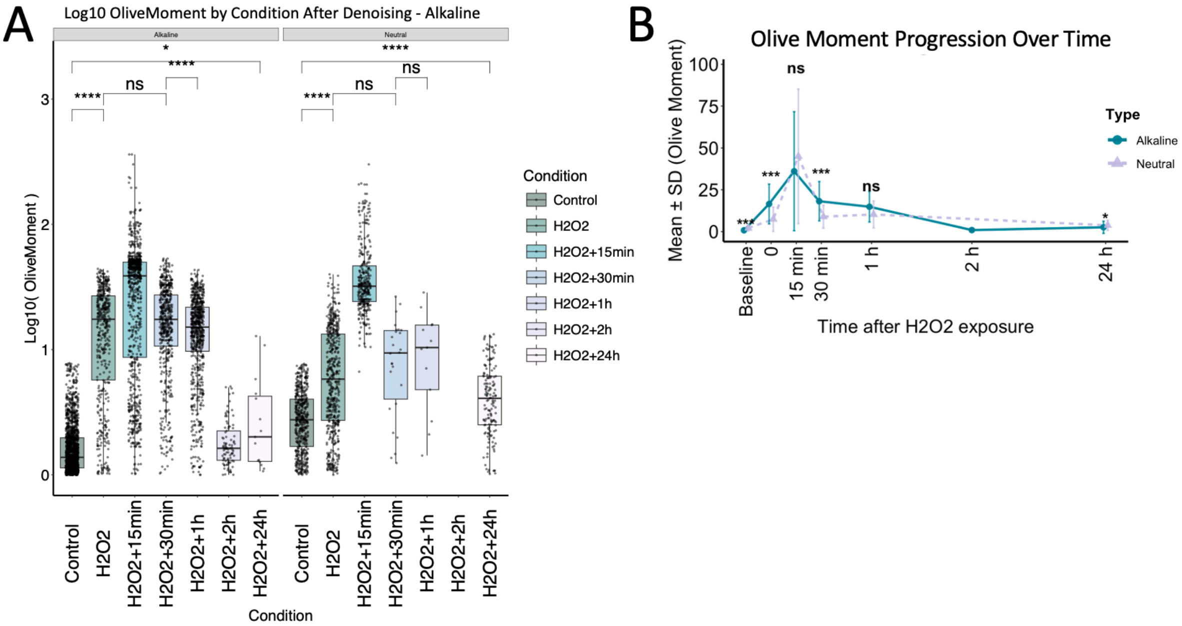



**S2. Time-dependent resolution of oxidative DNA damage following $H_2O_2$ exposure.**
(A) Quantification of DNA damage by OpenComet analysis of Olive moment (log scale) under alkaline and neutral comet conditions. CCD1 fibroblasts were exposed to $H_2O_2$ (250 µM, 15 min) and allowed to recover in DMEM for increasing time points (15 min, 30 min, 1 h, 2 h, and 24 h). Significant comparisons are indicated. (B) Time-dependent changes in Olive moment following $H_2O_2$ exposure. Mean ± SD values are shown from baseline to 24 h recovery. The teal line represents alkaline comet measurements, and the dashed lavender line represents neutral comet measurements.

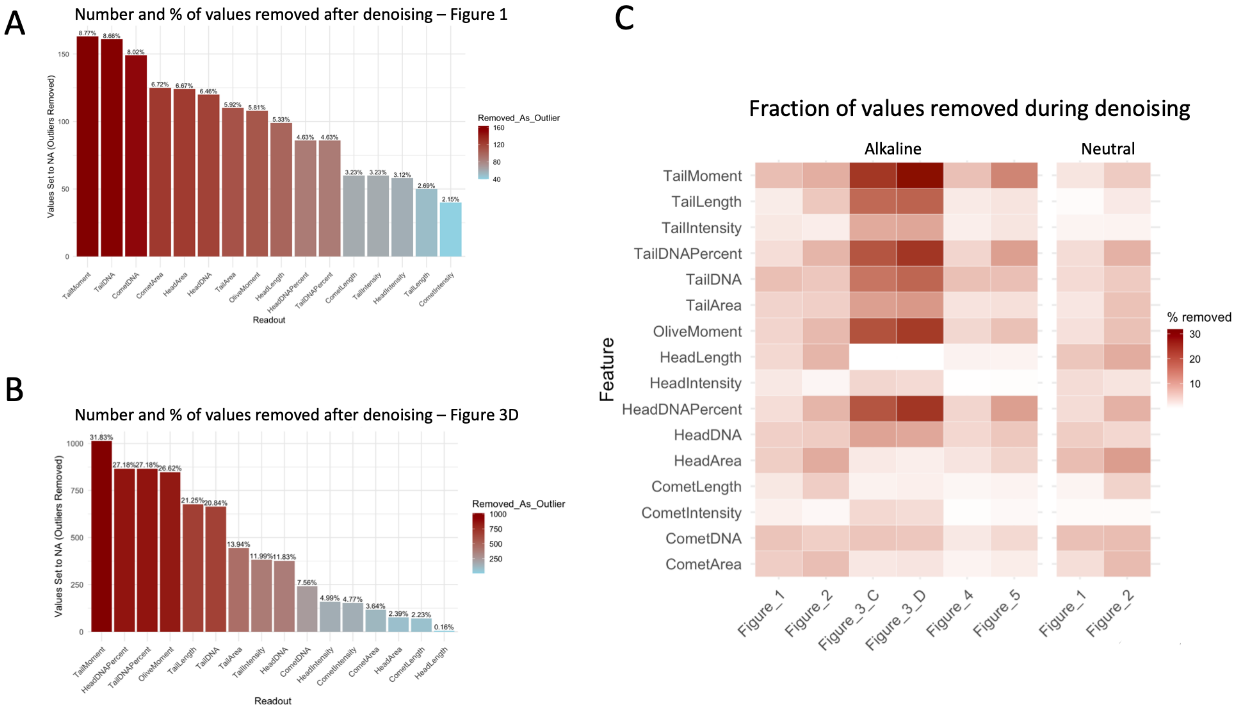



**S3. Dataset-specific impact of denoising across readouts.**
Panels A–B represent two independent datasets (dataset from figure 1 and 5 respectively). Bars indicate the number of values identified as outliers and removed during denoising for each readout, with color intensity reflecting the absolute number of removed values. The percentage of removed values relative to the total per readout is shown above each bar. Readouts are ranked by the number of removed values within each dataset, highlighting differences in denoising effects across datasets. (C) Heatmap showing the percentage of observations removed per feature and dataset using a within-condition ±3 MAD criterion around the median. Denoising was performed on the original measurement scale; darker shading indicates a higher fraction removed.

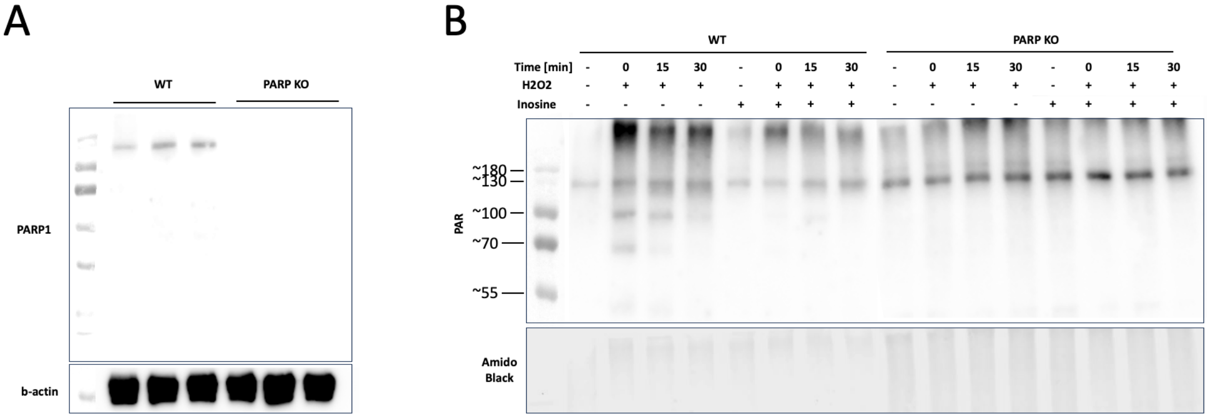



**S4. PARylation dynamics following oxidative stress in WT and PARP-KO fibroblasts.**
(A) Western blot analysis of PAR levels in WT and PARP-KO mouse fibroblasts exposed to $H_2O_2$ (250 µM, 15 min) and recovered for 0, 15, or 30 min in DMEM or DMEM supplemented with inosine (1 mM). Data are representative of n =3 independent biological replicates. (B) Validation of PARP1 knockout by Western blot analysis in WT and PARP-KO fibroblasts.

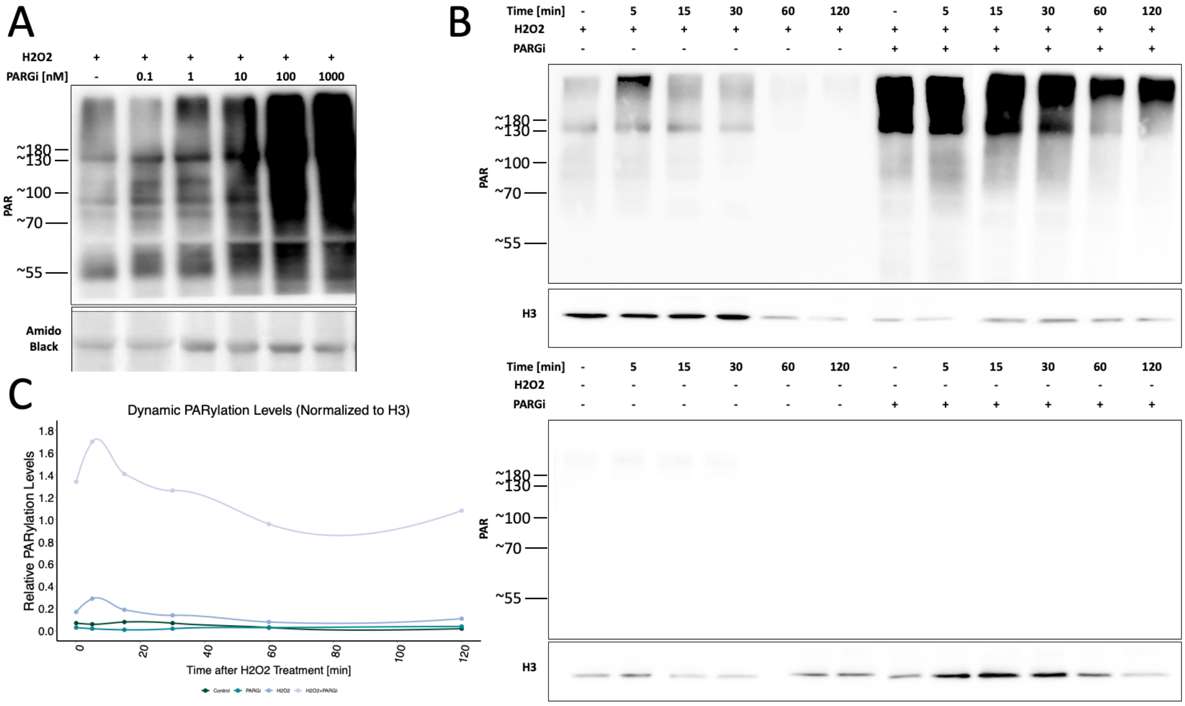


**S5. Optimization of PARG inhibition to monitor PAR dynamics following oxidative stress.**
(A) Western blot analysis of PAR levels in CCD1 fibroblasts exposed to $H_2O_2$ (250 µM, 15 min) and recovered for 30 min in DMEM supplemented with increasing concentrations of PARG inhibitor (0.1 nM–1000 nM). (B) Western blot analysis of PAR levels following $H_2O_2$ exposure or untreated conditions during recovery over time (0–120 min) in DMEM with or without PARG inhibitor (10 µM). (C) Quantification of PAR signal normalized to H3 levels showing PAR recovery dynamics over time in the presence of PARG inhibition. Data are representative of $n$ =3 independent biological replicates. For quantification of the smear, the signal intensity was measured over the defined molecular-weight region of interest (150-80 kDa) using ImageJ. Background-subtracted integrated density was calculated for each lane and normalized to H3 protein.

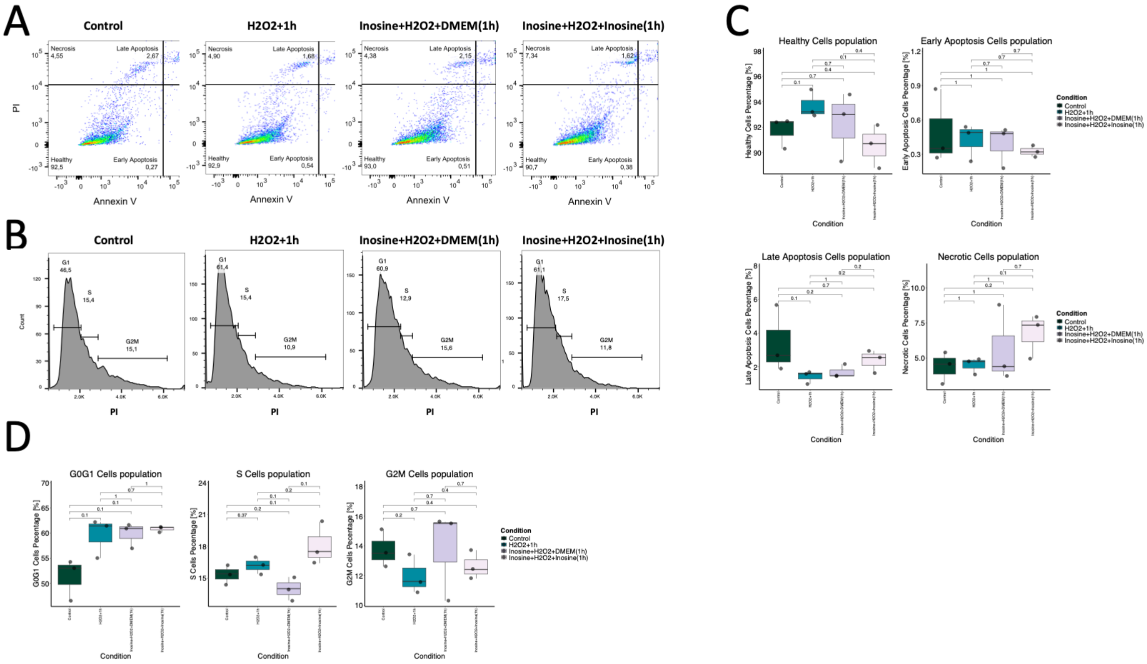


**S6. Inosine treatment does not alter apoptosis or cell cycle progression following oxidative stress.**
(A) Representative Annexin V/PI flow cytometry plots showing cell populations classified as healthy, early apoptotic, late apoptotic, or necrotic under indicated conditions: untreated control, $H_2O_2$ exposure (250 µM, 15 min) followed by 1 h recovery in DMEM, and inosine pre- and post-treatment (1 mM). (B) Representative PI staining histograms showing cell cycle distribution across G0/G1, S, and G2/M phases under the same treatment conditions. (C) Quantification of cell viability and apoptosis markers, showing percentages of healthy, early apoptotic, late apoptotic, and necrotic cells. (D) Quantification of cell cycle distribution, showing percentages of cells in G0/G1, S, and G2/M phases. No significant differences were observed between conditions.

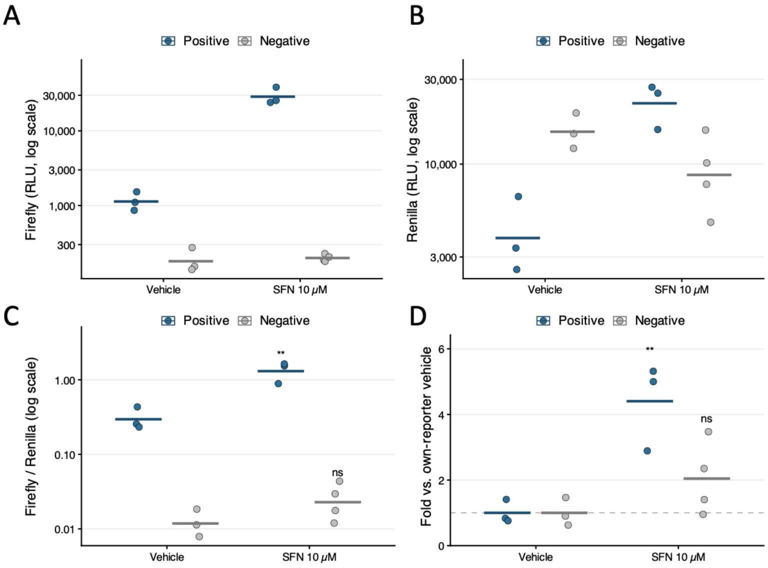


**S7. Negative-reporter control for the ARE-luciferase assay.**
Cells carrying the ARE reporter (Positive) or a negative-control reporter (Negative) were treated with vehicle or sulforaphane (SFN, 10 µM) for 24 h. (A) Firefly luminescence (RLU, log scale). (B) Renilla luminescence (RLU, log scale). (C) Firefly/Renilla ratio (log scale). (D) Firefly/Renilla ratio as fold change relative to the vehicle mean of the same reporter (dashed line). Dots show individual wells ($n = 3$ for vehicle, $n = 3$ for SFN with the Positive reporter and $n = 4$ for SFN with the Negative reporter) and bars show the mean. **$p < 0.01$, ns, not significant, SFN versus vehicle within each reporter (two-sided Welch's t-test on log10-transformed Firefly/Renilla values).
